# Inferring ancestral interaction networks along a phylogeny with the PhyloSystemX tool brings new lights on the transition to animal multicellularity

**DOI:** 10.64898/2026.12.02.770777

**Authors:** Hugo Bonnefous, Yu Zhang, Mary J. O’Connell, Philippe Lopez, François-Joseph Lapointe, Eric Bapteste

## Abstract

Interactions between biological entities, such as protein-protein interactions, evolve during time, modifying the organization of the complex biological networks they underly. However, most current systems biology approaches focus on the extant state of biological interaction networks, with little exploration of their flexibility and past evolution. Here, we propose PhyloSystemX, a generic parsimony-based tool to infer ancestral states of interaction networks from contemporary networks and the corresponding phylogeny. By simulating the evolution of interaction networks along a tree, we showed that the inferences coming from our tool are robust to low-quality inputs (either sparse networks or false-positive interactions). Then, we used PhyloSystemX to infer the interactomes of the last common ancestors of Metazoa and Choanozoa, to explore the rewiring of interactions that could be associated with the transition to animal multicellularity. We found that lost interactions were mostly due to the loss of central vertices, whereas new interactions were gained by edge rewiring between vertices that already existed. We also identified degree changes of critical vertices and functional innovations that are associated with more regulation and intercellular communication, in a way that is compatible with the transition to animal multicellularity. Combined these results illustrate how inferring ancestral networks can shed new light on our understanding of major evolutionary transitions.

## Introduction

Interactions underlie biological organization at every scale, contributing to complex properties, from cellular metabolism to ecosystem resilience (Toju et al. 2024). However, it is challenging to study how molecular interactions evolved over time, hindering our understanding of how biological pathways, structures, life forms and complex properties emerged during evolution (Watson et al. 2020). In recent decades, biological entities and their interactions have been widely represented as networks and studied in the framework of systems biology (Delmas et al. 2019; Panditrao et al. 2022). In these so-called “interaction networks”, vertices (or nodes) represent biological entities and edges represent their interactions. For example, protein-protein interaction (PPI) networks represent physical or functional associations between different proteins.

Importantly, the focus of systems biology has been largely restricted to extant contemporary networks (for example, concerning protein-protein interaction networks), and studies focusing on the evolution of such networks at a large scale are still poorly represented (Navlakha and Kingsford 2011; Jin et al. 2013; Reinke et al. 2013; Alhindi et al. 2017; Zhang et al. 2018). If we could obtain successive snapshots of the evolution of an interaction network, we could retrace the history of interactions between its components and understand how such complex systems emerge in biology, for instance giving new insights on a major evolutionary transition such as the emergence of animal multicellularity. To realize this goal, we need tools capable of inferring ancestral states of biological interaction networks. In the case of protein-protein interaction networks, some success has been made to date with probabilistic models (e.g. Pinney et al. 2007; Liebeskind et al. 2019) or parsimony e.g. “Parana” (Patro et al. 2012; Patro and Kingsford 2013). However, to calibrate inferences, probabilistic models are based on branch length of gene trees or species trees, that are not always available or confidently estimated (Schwartz and Mueller 2010; Watanabe et al. 2025). And in the case of the parsimony based tool “Parana” (Patro et al. 2012), there is a legacy issue as it is based on Python 2 (https://github.com/emresefer/Parana/tree/master), that is not supported since 2020. Updates to this, *i.e.* Parana2 (Patro and Kingsford 2013), has an extremely promising benchmark but does not appear to be fully deployed in a ready-to-use version – the release available at the time we write this introduction being annotated as “pre-release for reviewer purposes only” (https://github.com/kingsfordgroup/parana2). Thus, in a time where interaction data across the Tree of Life is increasingly accessible due to the improvements of massive “OMICs” approaches (Miryala et al. 2018; Hawe et al. 2019; Yugandhar et al. 2019), we are lacking a generic parsimony-based tool capable of inferring any type of ancestral interaction network based on contemporary data under very generic assumptions.

Here, we introduce PhyloSystemX available at https://github.com/hugo-bonnefous/PhyloSystemX - a bioinformatic tool to infer ancestral states of evolving interaction networks. From a phylogenetic tree and a set of interaction networks corresponding to the leaves of the tree (inputs), PhyloSystemX computes an ancestral network for every internal node of the tree (outputs). This creates a whole dataset of successive ancestral networks, allowing us to study the evolution of interactions over time and across a phylogeny. We rigorously tested the performance of PhyloSystemX by simulating the evolution of protein-protein interaction networks obtaining reliable inferences even with sparse input data. To demonstrate the discovery potential of our approach, we applied PhyloSystemX to investigate the early evolution of animals through the reconstruction and topological analyses of the ancestral interactomes of the last animal common ancestor (LACA) and of its most recent common ancestor (the last common ancestor of Animals and Choanoflagellates, that we called BLACA for “Before LACA”).

## Methods

### Inference algorithms

In molecular interaction networks, vertices usually represent genes or proteins, and edges represent their interactions. To compare interactions (edges) between networks, homology (or orthology) labels must be mapped onto these networks. This labeling transforms “gene” networks into “orthogroup” networks, following (Watson et al. 2020). Therefore, PhyloSystemX requires interaction networks of orthologs (or homologs) families as inputs in addition to the phylogenetic tree of all the investigated species (multifurcations are allowed, and branch lengths are not needed since only the topology of the tree is used).

To reconstitute an ancestral network, we need to infer (1) its vertices, and (2) its interactions. Vertices (orthology or homology groups) that already existed in each internal node of the input tree are computed first. To do so, PhyloSystemX uses a standard Dollo’s parsimony inference (Farris 1977) for each vertex, because such a given vertex should have appeared only once in the tree and we want to minimize the number of times this vertex disappeared along the tree. This first step returns a list of vertices for each internal node of the tree (i.e. a list of vertices for each ancestral network). To disambiguate the term “node” in this article, we use “vertex/vertices” to refer to the component of an interaction network, and we restrain “node” to describe the internal structure of a phylogenetic tree (where an internal node represents the last common ancestor of two or more leaves).

Second, ancestral interactions (edges) that existed at each internal node, *i.e.* at each ancestor of the input tree, are inferred, using two different algorithms implemented in PhyloSystemX: (1) Dollo’s parsimony and (2) a modified version of the Sankoff’s algorithm - a standard parsimony algorithm to infer ancestral states of a character (Fitch 1971; Sankoff 1975; Felsenstein 2004) - that we called SAMN (for Sankoff’s Algorithm Modified for Networks). Ancestral edges are inferred one by one in both cases, then combined to build ancestral networks. Dollo’s parsimony and SAMN can be used independently or combined to obtain a consensus inference, since they do not rely on the same evolutionary hypotheses. Dollo’s parsimony (1) considers interactions as mostly rigid and rarely rewired during evolution, assuming that a broadly found interaction should always be vertically inherited from a common ancestor. The SAMN (2) (Supplementary Materials Figures 1-2) considers interactions annotated as a binary state (existing/not existing) as more prone to rewire, potentially appearing and disappearing several times along the tree The SAMN algorithm requires a transition matrix, listing costs of gain and loss of edges. Here, we used a symmetric default matrix, where any change costs 1 (either gain or loss) and no change costs 0, but the user can modify these values to match other evolutionary scenarios or hypotheses. When two possible ancestral states (existing/not existing) are equiparcimonious, the Sankoff’s algorithm is unable to choose a state and returns an “uncertain” status instead. The “permissive” version of SAMN considers this “uncertain” status as “existing”, while the “conservative” version considers this “uncertain” status as “not existing”.

### Simulation of networks evolution

To benchmark the reliability of PSX, we simulated *in silico* the evolution of networks along a phylogenetic tree, as a reference dataset. Our model of evolving networks integrates critical evolutionary events such as vertex gain, vertex deletion, edge gain and edge deletion, that we suspect to be the most critical to assess the reliability of our tool. We used Ornstein-Uhlenbeck processes to control network evolution (see below), allowing networks to grow and shrink randomly, while avoiding networks disappearing completely. Such processes have been widely used in evolutionary biology, mostly to model evolution of quantitative characters under purifying selection around an optimal value (Uhlenbeck and Ornstein 1930; Hansen 1997; Blomberg et al. 2020).

An Ornstein-Uhlenbeck process models a random fluctuation of a parameter X (for example: the number of vertices) around a mean value µ, with an elastic force pulling back X when it diverges too much from μ. The more X diverges from μ, the stronger is the force that pulls it back, avoiding huge divergence from the mean. In our simulations, we used such processes in a discrete form that follows:

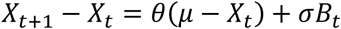

Where µ is the mean value of the parameter X over the process, θ is the strength of the elastic force, B is a random noise value drawn from the centered normal distribution N(0,1) and σ is a coefficient modulating this random noise.

To restrain the space of parameters to explore, we set σ depending on μ and θ. To do so, we arbitrarily forced that >95% of the values of X fall in the range [*μ* ± 0.2*μ*] during the simulation. Since X follows asymptotically a gaussian distribution with:

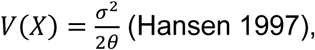

we decided to set *0*.*2 µ* = *2* √*V*(*X*) (the standard deviation being noted √*V*(*X*) here, since *σ* already represents the random noise modulating coefficient in the Ornstein-Uhlenbeck process). It comes that:

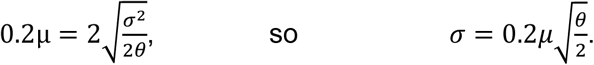

This way, we entirely describe our Ornstein-Uhlenbeck processes by choosing the values of μ and θ.

The next steps involved simulating network evolution along species trees. For this, we generated random binary trees of two different topologies: either perfect balanced trees (perfectly symmetrical) or pectinate trees (perfectly asymmetrical), with 16 leaves, as follows. First, we generated ultrametric trees (either symmetrical or asymmetrical) with evenly spaced internal nodes. Then, to model variation in evolutionary rates along a tree, we multiplied each branch length by a random factor between 0.5 and 1.5 (uniform law). Finally, to conserve the same total branch length for all trees, we normalized them to match a common value (240 evolutionary changes on a tree).

To study the effect of tree length on the performance of the inference, we built three more versions of each tree generated as explained above, by multiplying the length of every branch of the tree by a given “EF” — expansion factor (we used x2, x3 and finally x5). Thus, we obtained a combination of trees of various topologies and lengths.

To study how a larger dataset (more input networks) would influence the results of the inference for a given clade, we also built trees of fixed root-to-leaves average distance, where the number of leaves varies (16, 32 or 64 leaves). Precisely, we used symmetrical and asymmetrical trees (16 leaves) with EF x3 and x5 as references for a total number of evolutionary changes among the whole tree. Then, we determined the average distance from root to leaves in these reference trees (root-leaf distance: 96 evolutionary changes for symmetrical tree with EF x3; 80 for asymmetrical tree with EF x3; 160 for symmetrical tree with EF x5; 135 for asymmetrical tree with EF x5) and fixed this parameter to generate new trees with the same root-leaves distance, either with 32 or 64 leaves.

Then, we made networks evolve along the branches of all these trees, from root to leaves, to generate reference datasets of ancestral networks. More precisely, we made networks evolve by successive discrete steps. At each step of evolution, we obtained a child network from its parent by (1) computing the number of vertices of the child network using an Ornstein-Uhlenbeck process (OU-1), (2) adding or removing vertices from the parental network to match the new value, (3) computing the number of edges of the child network using a second Ornstein-Uhlenbeck process (OU-2), (4) adding or removing edges from the parental network to match the new value.

The Ornstein-Uhlenbeck process OU-1 used the number of vertices of the parental network *N*_t_ to provide the number of vertices of the child network *N*_t+1_. It was parametrized with µ=1,000 and θ=0.001. The Ornstein-Uhlenbeck process OU-2 used the edge density of the parental network *D*_t_ to provide the edge density of the child network *D*_t+1_. We then computed the number of edges of the child network *E*_t+1_ = (*N*_t+1_ × (*N*_t+1_ − 1))/2 × *D*_t+1_. OU-2 was parametrized with µ=0.02 and θ=0.001. To test the influence of faster evolution on our predictions, we also simulated a complementary scenario with OU-1 parametrized with µ=1,000 and θ=0.01, and OU-2 parametrized with µ=0.02 and θ=0.01, driving network change at a higher rate (a higher elastic force θ driving larger variations in the number of vertices and the density, Supplementary Materials Figure 3). Thus, the quantity of evolutionary changes in a given simulation results from a combination of tree length (representing time, and the number of evolutionary steps) and parametrization of OU-1 and OU-2 (representing evolutionary rate, and the degree of change during one evolutionary step).

When removing vertices or edges from a parental network, we choose them randomly among all existing vertices/edges (uniform law). However, when adding vertices or edges, we used two different evolutionary patterns in our simulations. In the so-called “uniform” pattern, new vertices were randomly linked to another vertex in the network (uniform law) and new edges were added between pairs of vertices randomly selected (uniform law, among non-already connected pairs). In the so-called “clustered” pattern, new vertices were linked to another vertex using preferential attachment (favorizing vertices proportionally to their degree)(Barabási and Albert 1999), and new edges were chosen to link two neighbors of a randomly selected vertex (uniform law, among non-already connected pairs of neighbors), thus forming a triangle. When it was not possible to form a triangle from the randomly selected vertex, we randomly linked it to another vertex instead (once again favoring other vertices of the network proportionally to their degree).

Seed networks at the root of the trees were generated by evolving random Erdös-Renyi networks (1,000 vertices, density = 0.02) during 1,000 steps under the evolutionary conditions to be tested on the trees (i.e. “clustered” or “uniform” evolutionary pattern, and “slower” or “faster” evolution depending on the parametrization of Ornstein-Uhlenbeck processes). This pre-evolution step guarantees our seed networks already faithfully represent the topology emerging from the tested evolutionary conditions. For instance, we observed that 1,000 steps were sufficient to make both the average clustering coefficient of the network and the median degree of vertices converge to a relatively stable value in the various conditions of our benchmark (Supplementary Materials Figure 4).

Finally, from a seed network at the root emplacement of the tree, we traversed the test tree down to the leaves and made the network evolve as previously described (“clustered” or “uniform” pattern, “fast” or “slow” evolution). The length of each internal branch of the tree indicates the number of successive evolutionary steps. At each bifurcation, we saved the current state of the evolving network, and two independent evolutionary paths continued from this “common ancestor” network, one per child branch. This way, we obtained a network for each internal node and for each leaf of the tree.

### Estimation of the absolute evolutionary time of the simulations

Mapping simulations of evolution of networks to an absolute evolutionary time is a complex task, because of the diversity of processes with overlapping effects that are involved (gains and losses of vertices and edges) and the difficulty to estimate stable parameters from real data. However, the probability of losing already-existing interactions between stable vertices or to rewire edges of such a network has been estimated by previous authors at a time rate of about 2.10^-4^/Myr/interaction (Beltrao and Serrano 2007; Qian et al. 2011; Reinke et al. 2013; Sun et al. 2014), with a maximum estimate of 10^-3^/Myr/interaction (Lewis et al. 2012). We used a simple mathematical model to estimate the time (in Myr) necessary to lose a given proportion of edges initially existing in a network (in absence of vertex loss). Then, we simulated the evolution of networks as explained before, but without vertex gain/loss (setting both θ and σ to 0 in OU-1), and checked how many simulation steps were necessary to reach the same proportions of initial edges being lost. By doing so, we were able to estimate the absolute time represented by a given number of steps in our simulations, at least in terms of edge rewiring (Table 1).

**Table 1:**
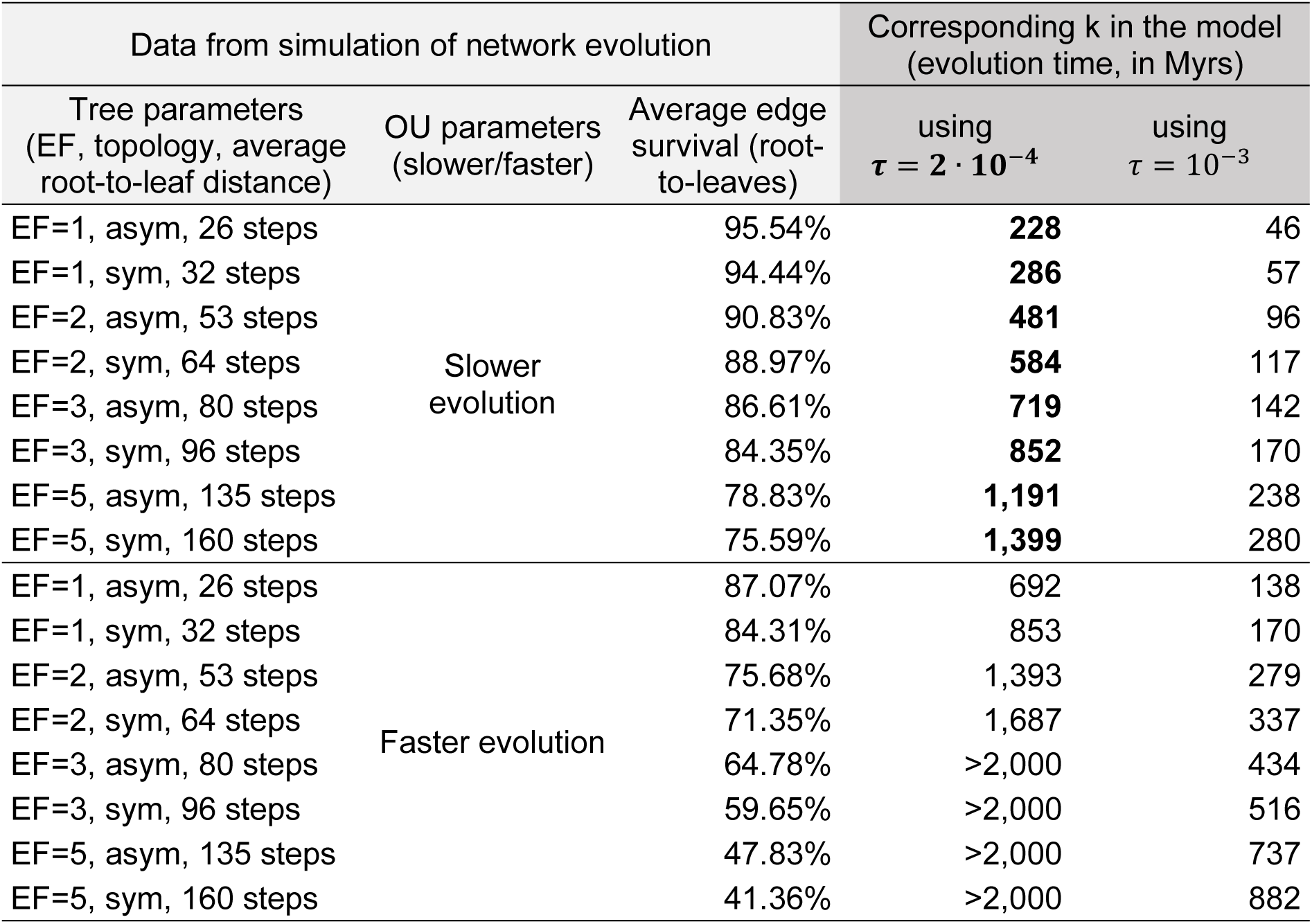
Estimates of the absolute time associated to the simulations in the benchmark. We listed the average root-to-leaf distance of all tree conditions (EF 1/2/3/5, and topology symmetrical/asymmetrical) used in our benchmark (in terms of number of simulation steps, rounded down to the nearest integer). Then, we simulated the evolution of a single network without vertex loss/gain during >1,000 steps (100 iterations) under slower and faster evolution parametrization of OU processes and measured the average survival values associated with these root-to-leaves distances. Finally, we computed the values of s(k) for various times k (for two different values of τ) and looked for the survival values estimated by the model that were the closest to the simulated ones. Depending on the value of τ in the model, the time estimations for a given set of simulation conditions vary by a factor 5, which illustrates how much our sparse knowledge of network evolution makes difficult to match confidently simulation parameters to real-time evolution, even with simplifying hypotheses (such as no vertex gain/loss).

To model the loss of edges, with τ being the rate of loss per Myr, we know that the probability of an edge to survive k Myrs is:

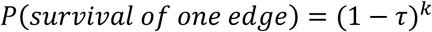

Considering all edges evolve independently under the same conditions, the average number of edges still existing after k Myrs, among the N initial edges is:

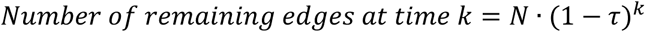

and since we are looking for a proportion of initial edges, by dividing by N, we obtain the survival function s that gives the average proportion of edges still existing after k Myrs:

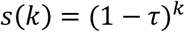

We computed this model for two values of τ: the most mentioned value of 2.10^-4^/Myr/interaction and the extreme upper value of 10^-3^, and we estimated the time covered by our trees under these two models (Table 1). Using the reference of 2.10^-4^ changes/Myr/interaction, we confirmed that our trees were long enough to reach evolutionary times around 700 to 900 Myrs under the “slower” parametrization of OU-2 (for EF 3 and higher). According to the TimeTree database (Kumar et al. 2022), this is compatible with the age of the last common ancestors of animals (about 750 Myrs) and of Choanozoa (about 892 Myrs) that we inferred when applying our tool to real biological data. So, we conserved this “slower” parametrization for the benchmark of our tool.

### Benchmark and statistical analyses

To benchmark our inferences, we used the networks obtained at leaves (the terminal simulated networks) and the corresponding simulated tree as inputs for PhyloSystemX to infer ancestral networks. For each internal node of the input phylogenetic tree, we then compared the simulated ancestral network to the inferred one and determined the recall and the precision of the inference for edges. The recall 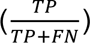 indicates what proportion of edges in the simulated ancestral network has been found by the inference: (where TP means “true positive”, FN “false negative” and FP “false positive”). The precision 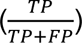 indicates what proportion of edges in the inferred network really exists in the simulated ancestral network.

To assess the robustness of our tool against perturbation such as sparse input data and false positive input data, we simulated different scenarios of network evolution, listed in Table 2. We added noise in leaf networks by randomly adding or removing a given proportion of interactions (selection of edges following a uniform law). We also tested the effect of missed homology, considering genome annotation might still miss some homology relationships across species. To do so, we randomly removed a given proportion of vertices in each leaf network. For each scenario, we computed 150 independent simulations and followed the above benchmark protocol for each one separately. A visual synthesis of the benchmark is proposed in Supplementary Materials Figure 5.

**Table 2:** The different scenarios tested during the benchmark. All these scenarios have been tested independently for symmetrical and asymmetrical trees. The green areas indicate what parameters were the focus of a given set of scenarios: either conditions of evolution (speed/pattern/tree length), sparse input data (edge loss, missed homology), false positive input data (edge gain) or size of the input dataset (number of leaves). “Evolution speed” refers to the parametrization of Ornstein-Uhlenbeck processes; “evolution pattern” refers to how vertices and edges are added to networks during the simulation; “edge loss”, “edge gain” and “missed homology” refer to modifications of leaf networks after the simulation and before the inference (mimicking biased input data). “Edge loss” refers to a proportion of edges randomly lost by leaf network (modelling sparse input data) before the inference; “edge gain” refers to a proportion of false-positive edges randomly gained by leaf network (modelling false positive input data) before the inference; and missed homology refers to a proportion of vertices not annotated in leaf networks (modelling sparse input data), and therefore lost for the inference. We decided to test perturbation scenarios under the clustered evolution pattern, because it was our best attempt to mimic topological features of the real networks of our dataset (Supplementary Materials Figure 4), and a “slower” evolution parametrization that was consistent with the age our biological inferences for trees with EF=3 (see Table 1)

| Evolution speed | Evolution pattern | Tree lengths | Edge loss | Edge gain | Missed homology | Number of leaves |
|---|---|---|---|---|---|---|
| Slower | Clustered | x1, x2, x3, x5 | 0% | 0% | 0% | 16 |
|  | Uniform |  |  |  |  |  |
| Faster | Clustered |  |  |  |  |  |
|  | Uniform |  |  |  |  |  |
| Slower | Clustered | x1, x3 | -10% | 0% | 0% | 16 |
|  |  |  | -25% |  |  |  |
|  |  |  | -50% |  |  |  |
|  |  |  | 0% | +5% | 0% | 16 |
|  |  |  |  | +10% |  |  |
|  |  |  |  | +25% |  |  |
|  |  |  | 0% | 0% | -5% | 16 |
|  |  |  |  |  | -10% |  |
|  |  |  |  |  | -25% |  |
|  |  | x3, x5 | 0% | 0% | 0% | 16 |
|  |  |  |  |  |  | 32 |
|  |  |  |  |  |  | 64 |

The 150 iterations of every scenario were grouped for analysis. For each tree topology, we determined the phylogenetic depth of inferred networks as the number of internal nodes separating them from the root in the tree (root having a depth of 0, nodes descending directly from the root having a depth of 1 and so on). Then, we averaged the recall or the precision of all networks inferred for the same phylogenetic depth across the 150 analyses. Error bars indicate the standard error of the mean. For a given phylogenetic depth, we also computed the proportion of vertices and edges conserved during the evolution from the ancestral network to a given leaf, in average, to quantitatively describe the amount of changes that occurred in the network. We refer to these results as “average network (or vertices, or edges) conservation” in corresponding figures.

When testing the effect of the number of leaves in the input dataset (16, 32 or 64), trees with more leaves had more internal nodes than trees with fewer leaves, but distributed across the same average root-to-leaves distance. We used as an x-axis the mean number of evolutionary steps that networks underwent since the root network, at a given internal node of the tree. By doing so, we could still average the 150 iterations for each tree condition (topology, EF, number of leaves), while comparing the performance of our algorithms between different numbers of leaves.

### Informatic languages, packages, and code availability

We used the language Python version 3.9.5 for simulation, inferences and benchmark analyses. Useful packages were NetworkX version 3.2.1 for network analyses and Dendropy version 5.0.1 (Moreno et al. 2024) for tree management. We built figures using R version 4.0.2, including the ggplot2 and patchwork packages, and Inkscape for global aesthetics. The tools used for the benchmark are available at https://github.com/hugo-bonnefous/PhyloSystemX (release v1.0.0). Supplementary data including results of the simulations/benchmark, and the inputs and outputs of PhyloSystemX applied to the evolution of animal multicellularity, are available at https://dx.doi.org/10.5281/zenodo.24691823.

### Application to the evolution of animal multicellularity

Species PPI networks were downloaded from STRING v12.0 (Szklarczyk et al. 2023). To enhance the reliability of protein-protein interactions, only non-homology based “experimental”, “database”, and “coexpression” evidence channels were retained and combined scores were recalculated following STRING instructions. Interactions with score ≥0.7 were kept, yielding high-confidence networks for 95 eukaryotic species. These 95 species were manually selected among all eukaryotic species available in STRING, to be phylogenetically representative of major eukaryotic groups, have high-quality PPI networks with numerous edges (after filtering), and exist in the OMA database, providing homology information. We then built a phylogenetic tree of these 95 species (no branch length, only topology) according to relevant literature (Heimberg et al. 2010; Bachvaroff et al. 2011; Burki et al. 2012; Betancur-R et al. 2017; Choi and Kim 2017; Lecointre and Le Guyader 2017; Burki et al. 2020; Li et al. 2021; Al Jewari and Baldauf 2023). The phylogenetic tree and the list of taxonomic IDs and species can be found in Supplementary Materials (Supplementary Materials, Data and Supplementary Materials, Figure 18).

Proteins from STRING were mapped to OMA proteins (database version: Nov 2022) (Altenhoff et al. 2024) following two steps: first, by a 100% sequence identity mapping, and then by using diamond blastp v2.0.14.152 (Buchfink et al. 2021) (E-value <1e−5 with >99% identity and mutual coverage); ambiguous cases with multiple hits were excluded. Proteins were then assigned to OMA rootHOGs (the largest of the nested homology families they belong to) using OMA orthoXML file. To avoid false-positive homology assignation, we excluded rootHOGs that contained mostly sequences of low complexity, as described in (Bonnefous et al. 2024). We also excluded the two largest rootHOGs of the dataset. The mapping from STRING protein IDs to their rootHOG is provided in Supplementary Materials, Data. We used this mapping to rename vertices of all 95 networks of our dataset, transforming protein interaction networks into homology group interaction network (also provided in Supplementary Materials, Data).

Ancestral PPI networks were inferred using PhyloSystemX. A SAMN conservative version was used to minimize false-positive ancestral interactions. Analyses focused on the inferred networks for BLACA, the last common ancestor of Metazoa + Choanoflagellata, and for LACA, the last common ancestor of animals. Local and global metrics from these ancestral networks were computed using NetworkX. The numbers of vertices and edges constitute global descriptors of overall network structure. By contrast, for the local metrics, we calculated degree and closeness centrality, which jointly characterize the positional importance of individual vertices within each ancestral network. After obtaining these values, we used the Kolmogorov–Smirnov (KS) tests to assess whether the distributions of these local metrics differed between the two networks. To determine whether differences in vertices centrality between the two networks were statistically significant, we employed a permutation-based significance test using an edge-rewiring approach. Specifically, for each vertex, we first calculated the observed centrality difference between the LACA and BLACA networks. We then generated a null distribution of centrality differences by performing 10,000 random network rewiring iterations, in which the edges of both networks were randomly reassigned while preserving the total number of vertices, edges, and the overall degree distribution. Two-sided p-values were derived by comparing the observed differences against this null distribution. To correct for multiple comparisons, we applied the Benjamini–Hochberg procedure to control the false discovery rate (FDR) at α = 0.05. Vertices with adjusted p < 0.05 were considered significantly different in centrality between networks.

To further interpret the evolutionary dynamics of regulatory interactions, vertices and edges were classified into three categories: LACA-specific components (gained features), BLACA-specific components (lost features), and conserved common components shared by both networks (appeared in both BLACA and LACA). Network-specific edges were additionally partitioned into three structural types: rewiring edges linking shared vertices with altered connectivity; one-network-specific vertex edges, where only one vertex is gained or lost; and two-network-specific vertices edges, where both vertices occur uniquely in a single network.

To characterize the functional composition of network vertices, we performed a comprehensive functional annotation using eggNOG-mapper (Huerta-Cepas et al. 2019; Buchfink et al. 2021; Cantalapiedra et al. 2021). All STRING proteins associated with our dataset were annotated with COG one-letter functional categories, and only annotations with e-values < 1e−5 were retained to ensure high confidence. When several functional annotations were obtained, we conserved them all (*e.g.* COG4862 was annotated as KTN, so we used K, T and N as its functional categories). These annotated STRING protein IDs were then mapped to the corresponding rootHOG vertices in our network. Because each rootHOG represents a higher-level orthologous group that may contain multiple STRING proteins, a single rootHOG vertex could aggregate multiple COG functional categories. To quantify the functional composition of each rootHOG and enable comparisons across vertices of different sizes, we normalized the number of proteins assigned to each functional category. The relative contribution *p*_ij_ of the function *j* within the rootHOG *i* was defined as 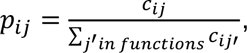 where *c*_ij_ is the number of proteins annotated with function *j* among *i*. For rootHOGs lacking a particular function, *p*_ij_ was set to zero, yielding a complete rootHOG-by-function matrix. The network-level functional proportion for category *j* was then calculated as the arithmetic mean across all rootHOGs, 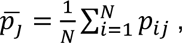, where *N* is the total number of rootHOGs.

To verify whether the distribution of COG functional annotations differed between BLACA-specific vertices, LACA-specific vertices and LACA/BLACA shared vertices, we conducted pairwise comparisons between these three groups. For each rootHOG vertex, the functional profile was represented as a vector of normalized COG proportions, where the proportion of each COG category was calculated as the fraction of STRING protein sequences annotated with that category, and proportions across all categories summed to one. RootHOGs lacking a given COG category were assigned a proportion of zero as we introduce above. For a given COG category, the distributions of normalized proportions across vertices in the two groups were compared using a two-sided Mann–Whitney U test, which does not assume normality of the data. To account for multiple testing across COG categories, p-values were adjusted using the Benjamini–Hochberg false discovery rate (FDR) correction. COG categories were considered statistically significant if the adjusted p-value was below the chosen threshold, with significance levels defined as FDR < 0.05 (*), < 0.01 (**), or < 0.001 (***).

## Results

### The quality of inferences depends on the evolutionary distance of the ancestral network from leaf networks

We computed the average recall and precision for every scenario of the simulation (*i.e.* a combination of evolutionary rate, tree length, tree topology, and various perturbations including increasing proportions of false positive edges, false negative edges and missed homology in leaf networks) for all ancestral networks having the same phylogenetic depth (*i.e.* number of internal nodes separating them from root), across all 150 simulations. In simulations with no perturbation, the recall logically decreased with nodes being deeper in the tree, showing that the more evolutionary events occurred to a network, the more difficult it is to reconstruct the totality of its ancestral states with our parsimony methods. The same occurred with either longer trees (higher number of evolutionary steps) or higher values of θ (stronger network modification at a given step), that also decreased the recall, all other conditions being equal (Figure 1, Supplementary Materials Figure 7). Overall, we observed that the average conservation of interactions between an ancestral network and its descending leaves tends to be positively correlated to the recall obtained for this ancestral network: the higher the conservation of interactions, the higher the computed recall (Supplementary Materials Figure 6).

**Figure 1:**
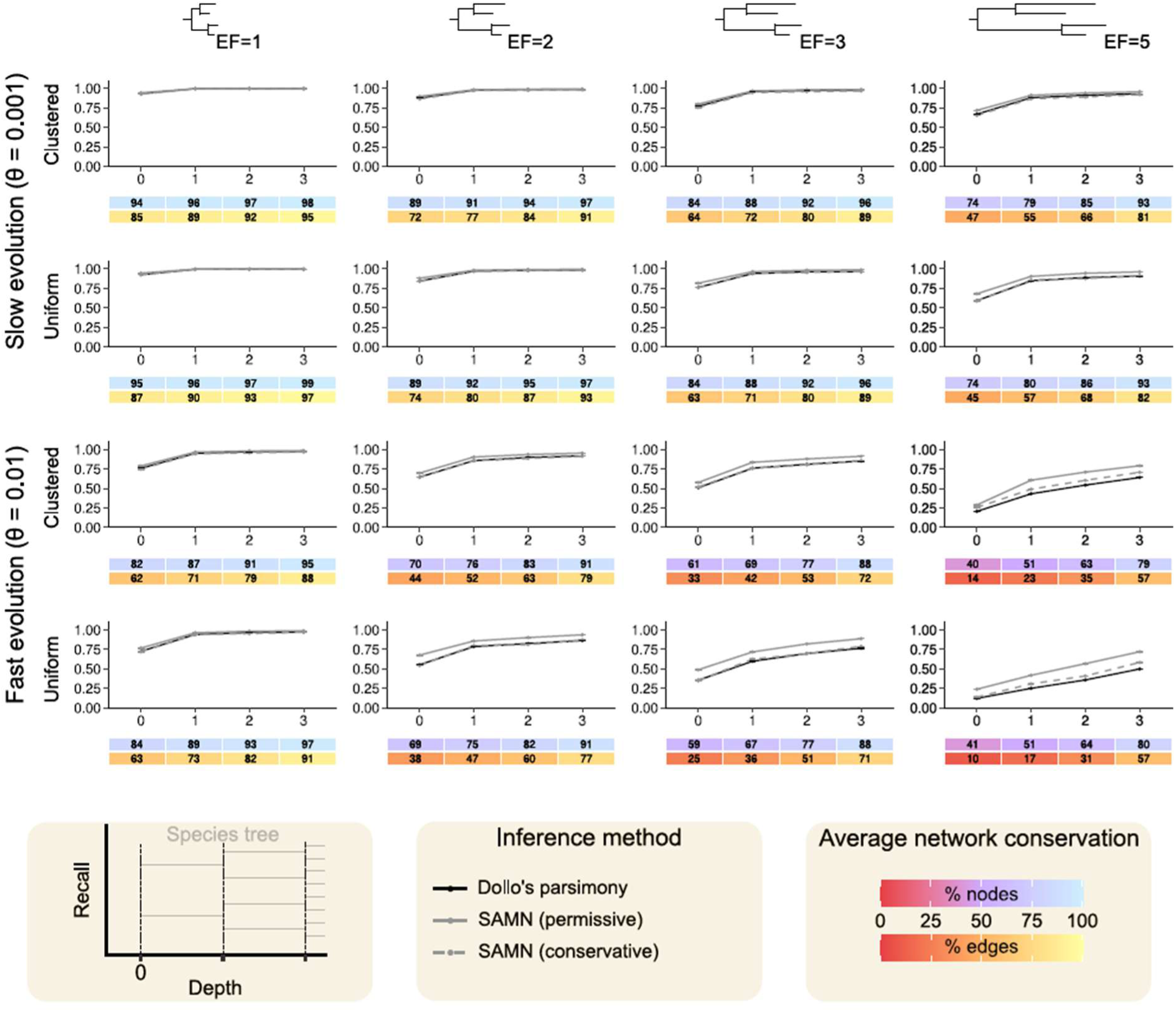
Recall of the three methods against various evolutionary conditions (for symmetrical trees). The varying parameters are the speed of evolution (faster or slower), the pattern of edge evolution (clustered or uniform) and the tree length (x1, x2, x3 or x5). Each point represents the average of 150 independent simulations. Error bars show the standard error of the mean.

The precision of inferences also tends to decrease with increasing phylogenetic depth of the inferred network, and a trade-off can be observed between recall and precision for the three algorithms tested: for a given set of conditions, the algorithm with the higher recall tends to be the one with the lower precision, and vice-versa. The SAMN-conservative has the higher precision in almost all conditions in absence of perturbation, with the notable exception of fast evolution (θ=0.01) over long distances (EF=5) with edges added uniformly in the network, where Dollo’s parsimony becomes the most precise (Figure 2, Supplementary Materials Figure 8). Interestingly, for all three methods, the precision was higher for networks evolving in the “uniform” way, compared to networks evolving in the “clustered” way. This might be because the “clustered” approach increases the probability of independent apparition of same edges at different places of the tree, thus providing more easily a false positive signal of common ancestry (see Discussion). These tendencies of a decreased recall with a higher value of θ or a longer tree were also observed for asymmetrical trees (Supplementary Materials Figures 7-8). Globally, using a uniform-type evolution of networks, either on symmetrical and asymmetrical trees, the precision of Dollo’s parsimony and SAMN-conservative falls under 80% only for a combination of maximal tree length (EF=5) and fast evolution (θ=0.01), for deep ancestral networks.

**Figure 2:**
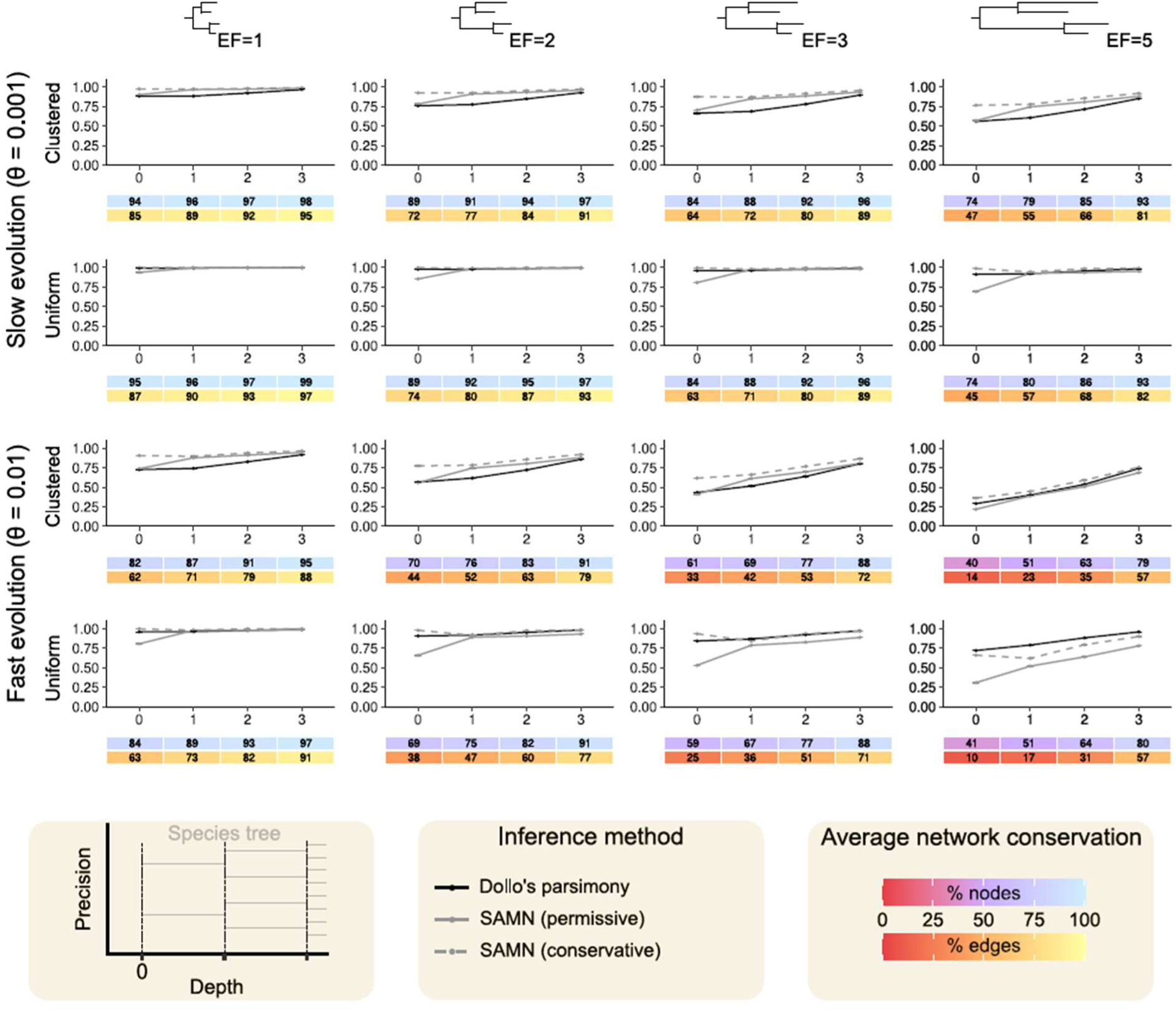
Precision of the three methods against various evolutionary conditions (for symmetrical trees). The varying parameters are the speed of evolution (faster or slower), the pattern of edge evolution (clustered or uniform) and the tree length (x1, x2, x3 or x5). Each point represents the average of 150 independent simulations. Error bars show the standard error of the mean.

### Sparse input data (edge loss) is associated with moderate decrease in recall, with Dollo’s parsimony and SAMN behaving differently

To assess the robustness of inferences to sparse input data (missing interactions in input data), we randomly removed 10%, 25% or 50% of edges in every input network, and compared the results with the 0% loss reference (using a “clustered, slow” evolution of networks). We expected missing edge to have a negative impact on recall, and no effect on precision. Indeed, we observed no decrease in precision with input edge loss, and even a slight improvement. This is probably due to a lower number of false negative inferences coming with the complete dataset of edges (Figure 3 and Supplementary Materials Figure 9).

**Figure 3:**
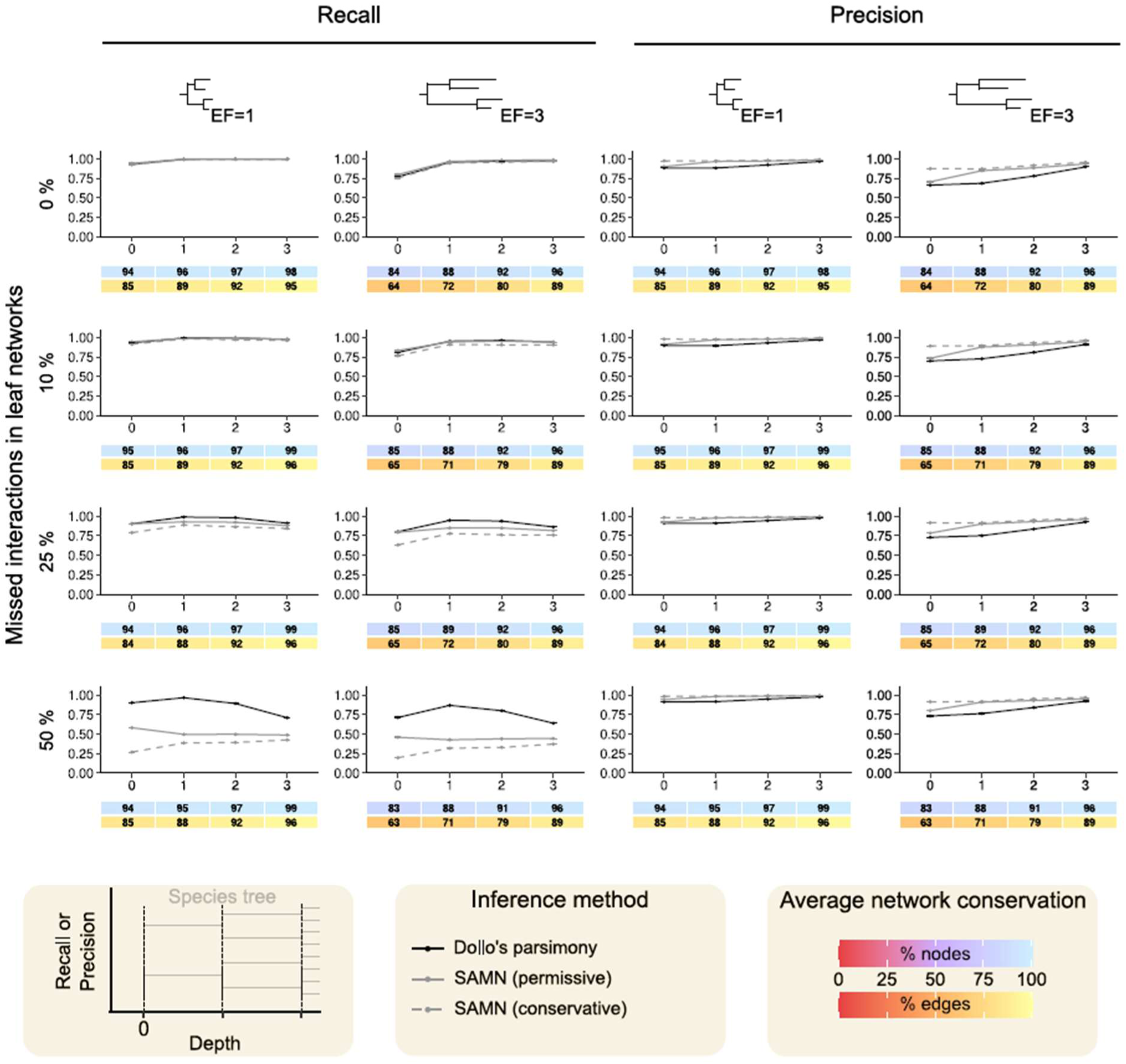
Recall and precision of the three methods against sparse input data: edge loss (for symmetrical trees). The varying parameters are the proportion of missed edges (0%, 10%, 25% or 50%) and the tree length (x1 or x3). Evolution is parametrized as slower and clustered. Each point represents the average of 150 independent simulations. Error bars show the standard error of the mean.

All inference methods remain robust to missing edges up to 25%, with an average (expressed in percentage points, %pt) of 10%pt decrease in recall in symmetrical trees (3%pt for Dollo’s parsimony, 9%pt for SAMN-permissive, 16%pt for SAMN-conservative, Figure 3) and 13%pt decrease in recall in asymmetrical trees (5%pt for Dollo’s parsimony, 12%pt for SAMN-permissive, 21%pt for SAMN-conservative, Supplementary Materials Figure 9). To obtain these results, we computed the decrease in recall (expressed in percentage points) between conditions 0% and 25% of missing edges, for each combination of tree topology, tree length, network depth and method of inference. Then, we averaged these values per tree topology and method of inference.

When 50% of edges are missing in input networks, the recall drastically decreases for SAMNs whereas Dollo’s parsimony still performs quite well (14%pt decrease in recall for Dollo’s parsimony, 50%pt for SAMN-permissive, 65%pt for SAMN-conservative in symmetrical trees; 16%pt decrease in recall for Dollo’s parsimony, 48%pt for SAMN-permissive, 62%pt for SAMN-conservative in asymmetrical trees). This can be explained by the functioning of the algorithms: when using a balanced cost matrix, SAMNs need a well distributed signal among leaves to be able to correctly infer the history of a character. The Dollo’s parsimony is more robust than other methods when confronted with missing edges, because an attenuated signal can propagate more easily to most of the tree. However, for the most recent ancestral networks having evolved just before leaves, it is necessary for Dollo’s parsimony to see the edge conserved in at least one of the two children leaves, making it more difficult to save the edge signal here than in deeper networks in the tree. Similarly, when the tree is asymmetrical, the only way to obtain a signal at the root with Dollo’s parsimony is to have conserved the edge in the deepest branching leaf, making it difficult to have a good recall conservation at the bottom of the tree. The combination of these phenomena explains the inverted U-shape of recall for Dollo’s algorithm, particularly in asymmetrical trees (Supplementary Materials Figure 9).

The most precise inference was SAMN-conservative (average precision for tree length x3, over all missing edges proportions and all node depths: 92% for symmetrical trees, 94% for asymmetrical trees), then SAMN-permissive (87% for symmetrical trees, 92% for asymmetrical trees), and finally Dollo’s parsimony (79% for symmetrical trees, 83% for asymmetrical trees).

### Sparse input data (missed homology) is associated with moderate decrease in recall, with Dollo’s parsimony and SAMN behaving similarly

Sparse input data can also refer to incomplete homology annotation across the input networks. This can occur when a homology mapping misses some members of a family due to fast evolution and divergence of some sequences of this family, for example. Since the comparison of edges between networks relies on good annotations of homology between vertices, losing vertices (or vertices’ labels) means losing edges. Thus, we expected to observe a loss in recall in case of missed homology in the input data. To simulate this incomplete annotation, we randomly renamed 5%, 10% or 25% of vertices in every input network, with unique labels unused in the rest of the dataset, thus removing these vertices from the network from the perspective of the inference (that relies on vertices mapping across leaf networks).

We observed a decrease in recall and no decrease in precision. Surprisingly, we also observed a slight increase of precision of the Dollo’s parsimony inference with higher proportions of missed homology (Figure 4 and Supplementary Materials Figure 10). Globally, all inference methods were robust to up to 25% of missing annotations, with few differences between inference methods. We observed an average 7%pt decrease in recall in symmetrical trees (10%pt for Dollo’s parsimony, 5%pt for SAMN-permissive, 6%pt for SAMN-conservative), and 9%pt decrease in recall in asymmetrical trees (12%pt for Dollo’s parsimony, 7%pt for SAMN-permissive, 9%pt for SAMN-conservative).

**Figure 4:**
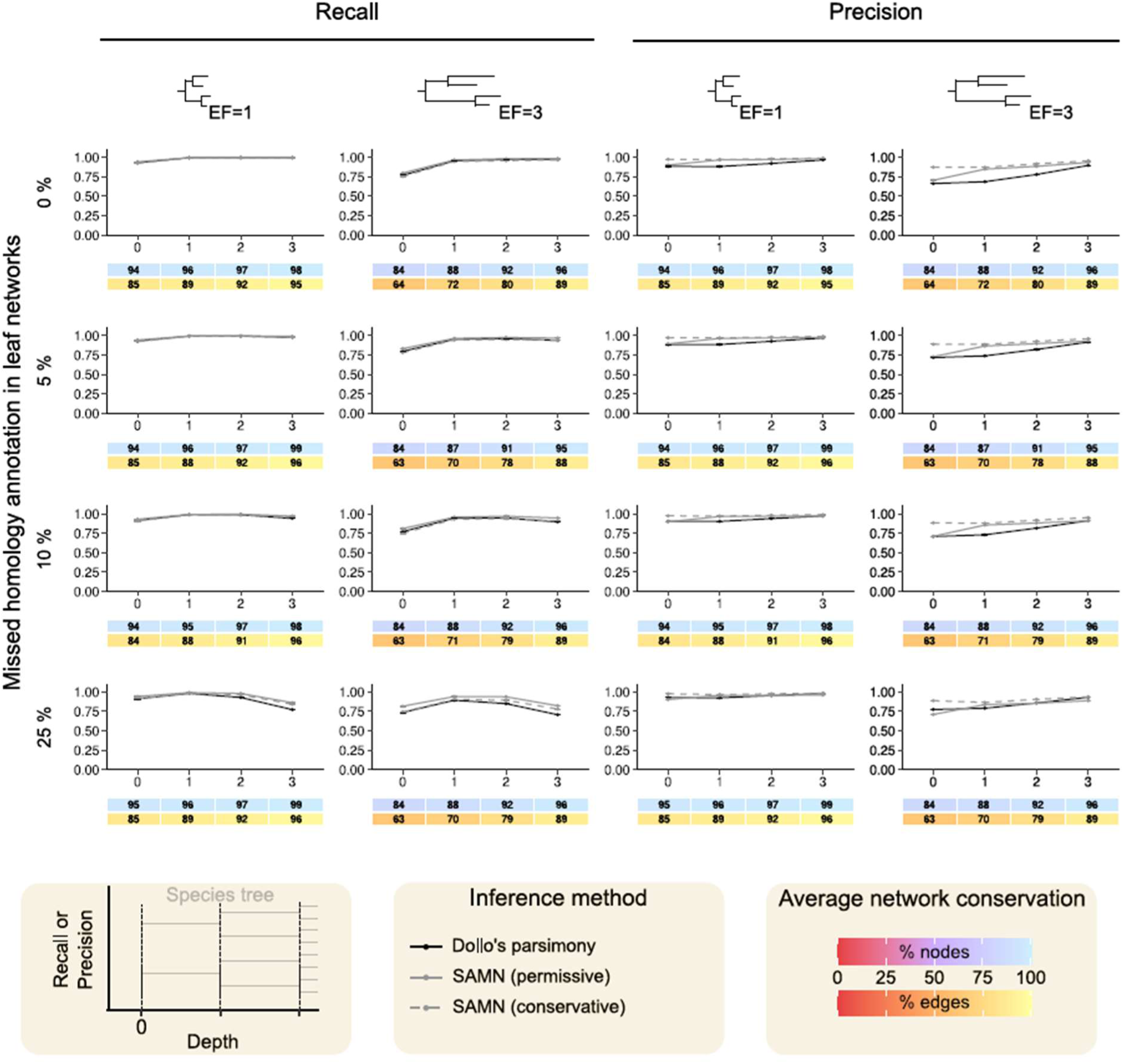
Recall and precision of the three methods against sparse input data: missed homology (for symmetrical trees). The varying parameters are the proportion of missed homology/vertices (0%, 5%, 10% or 25%) and the tree length (x1 or x3). Evolution is parametrized as slower and clustered. Each point represents the average of 150 independent simulations. Error bars show the standard error of the mean.

Comparing results obtained with missing edges and missed homology, the Dollo’s parsimony inferences behave similarly: losing vertices (and consequently edges) or losing edges directly is accompanied by a slight decrease in recall, mostly in nodes just before leaves, and in the root network of asymmetrical trees (causing an inverted U-shape of recall, as previously discussed). However, there is a strong difference in the behavior of SAMN inferences between these two conditions: we observe a strong homogeneous decrease in recall in case of missing edges (Figure 3, Supplementary Materials Figure 9), but a more robust “Dollo-like” inverted U-shaped behavior in case of missed homology (Figure 4, Supplementary Materials Figure 10). Importantly, with this small modification of the Sankoff’s algorithm (Supplementary Materials Figures 2 and 12-15), SAMN even slightly outperformed the original Dollo’s algorithm here.

In terms of precision, SAMN-conservative once again performed the best (average precision for tree length x3, over all missed homology proportions and all node depths: 90% for symmetrical trees, 93% for asymmetrical trees), then SAMN-permissive (84% for symmetrical trees, 89% for asymmetrical trees), and finally Dollo’s parsimony (79% for symmetrical trees, 82% for asymmetrical trees).

### False positive input data is associated with moderate decrease in precision, with SAMN being more robust than Dollo’s parsimony

Input interaction data can come with a lot of false-positive interactions, for example when interactions are predicted indirectly (as in the database STRING (Szklarczyk et al. 2023)) or obtained using methods with a high false-positive rate (*e.g.* meltomes (Searle 2024)). To assess the robustness of the inferences to false positive input data, we randomly added 5%, 10% or 25% more edges in every input network, and compared the result with the 0% gain reference (using a “clustered, slower” evolution of networks). We expected edge gain to have no impact on recall and a negative effect on precision. Indeed, we observed no change in recall (<1%pt for all conditions), and a very slight decrease in precision (Figure 5, Supplementary Materials Figure 11). All inferences remain robust to random edge gain up to +25%, with an average 2%pt decrease in precision in symmetrical trees (6%pt for Dollo’s parsimony, <1%pt for SAMN-permissive and SAMN-conservative) and 3%pt decrease in asymmetrical trees (7%pt for Dollo’s parsimony, 2%pt for SAMN-permissive, <1%pt for Sankoff’s conservative). Such a low effect of false positive input data on the quality of inferences is probably due to the low density of tested networks and to the random distribution of this false positive noise (see discussion). Overall, the SAMN-conservative algorithm still had the best precision (average precision for tree length x3, over all edge gain proportions and all node depths: 90% for symmetrical trees, 93% for asymmetrical trees), followed by SAMN-permissive (84% for symmetrical trees, 89% for asymmetrical trees) and finally Dollo’s parsimony (75% for symmetrical trees, 78% for asymmetrical trees).

**Figure 5:**
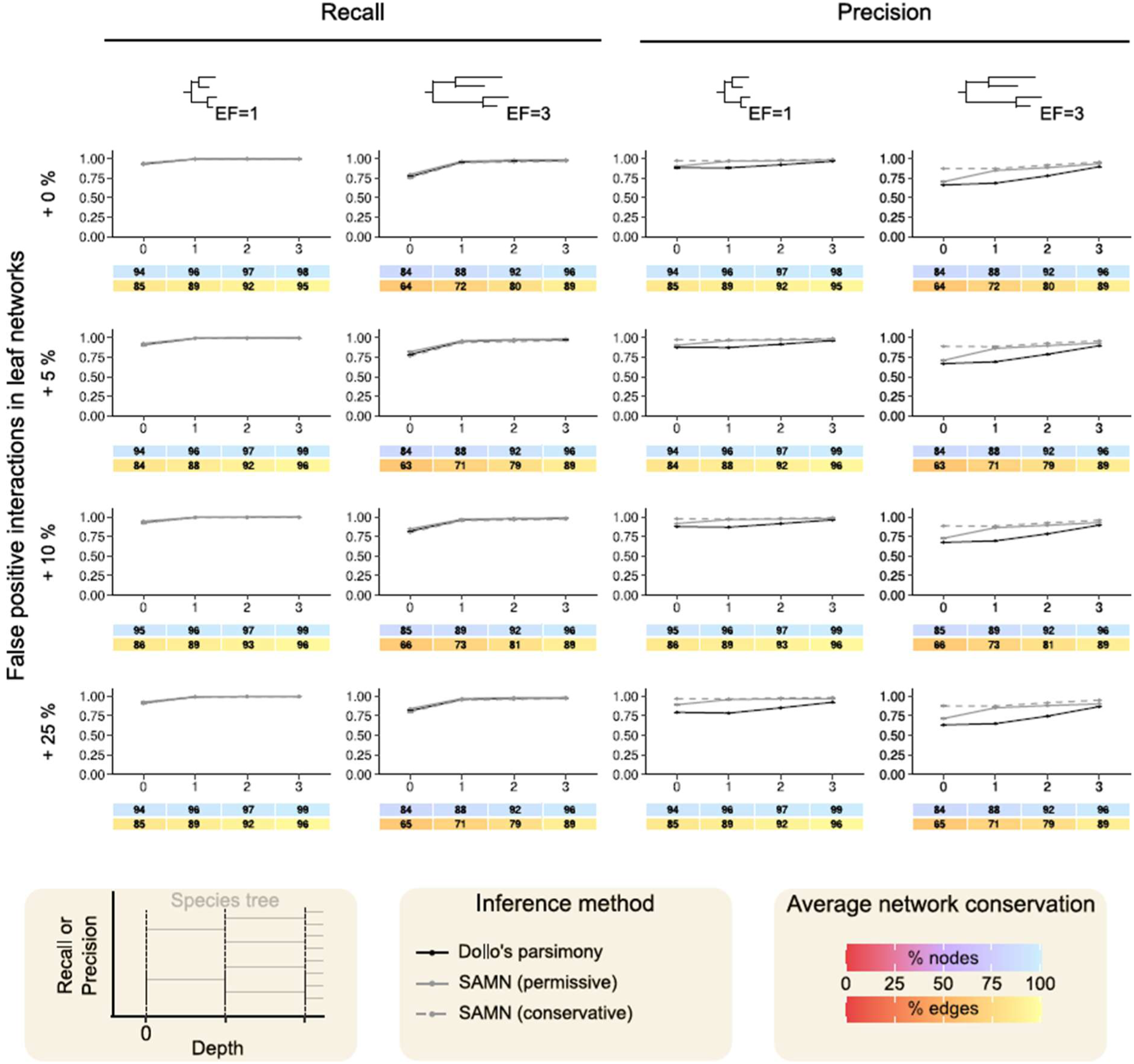
Recall and precision of the three methods against false-positive input data: edge gain (for symmetrical trees). The varying parameters are the proportion of supplementary false-positive edges (0%, 5%, 10% or 25%) and the tree length (x1 or x3). Evolution is parametrized as slower and clustered. Each point represents the average of 150 independent simulations. Error bars show the standard error of the mean.

### More leaves in the tree increase the recall for deep ancestral nodes, with precision remaining stable only for SAMN

We wanted to test whether increasing the number of species in the input dataset could improve the performance of the predictions. To do so, we compared inferences between trees having the same root-to-leaves average distance, but different numbers of leaves (16, 32 or 64). As before, we first computed the average recall and precision for all ancestral networks having the same topological phylogenetic depth (*i.e.* number of internal nodes separating them from root), grouped by conditions (tree length, tree topology, and number of leaves) across 150 simulations. Then, we averaged the performances obtained for all depths, for each condition (number of leaves, tree length and tree topology), and compared how results varied depending on the number of leaves (Supplementary Materials Figures 16-17).

For all tested trees, having more leaves in the input dataset increases the recall for all inference algorithms (comparison between 16 and 64 leaves; perfect symmetrical trees, EF=3: +4%pt for Dollo’s parsimony, +3%pt for SAMN-permissive, +4%pt for SAMN-conservative; perfect symmetrical trees, EF=5: +8%pt for Dollo’s parsimony, +6%pt for SAMN-permissive, +7%pt for SAMN-conservative; pectinate trees, EF=3: +3%pt for Dollo’s parsimony, +2%pt for SAMN-permissive, +3%pt for SAMN-conservative; pectinate trees, EF=5: +6%pt for Dollo’s parsimony, +4%pt for SAMN-permissive, +5%pt for SAMN-conservative; all recall scores belonging between 84% and 99%). The longer the tree (EF parameter), the bigger the recall improvement, suggesting that having a larger input dataset can be especially helpful to detect weak signals for deeper ancestral networks.

Increasing the number of leaves is associated with a slightly better precision for SAMN, but with a strong drop in precision for Dollo’s parsimony, up to a loss of 19%pt (comparison between 16 and 64 leaves; perfect symmetrical trees, EF=3 and EF=5: -12%pt for Dollo’s parsimony, +4-5%pt for SAMN-permissive, +2-3%pt for SAMN-conservative; pectinate trees, EF=3 and EF=5: -19%pt for Dollo’s parsimony, +2-3%pt for SAMN-permissive, +1%pt for SAMN-conservative). It is important to note that Dollo’s parsimony already had the lowest precision before this decrease, thus resulting in a dramatic drop of precision, sometimes below 50%, whereas SAMN-conservative precision never drops below 76% in tested conditions (Supplementary Materials Figures 16-17).

### Case Study: the transition to animal multicellularity

We used PSX on 95 eukaryotic PPI networks (Supplementary Materials Figure 18) to infer ancestral networks retracing aspects of the biology of ancestral organisms before and after the transition to animal multicellularity, i.e. BLACA (Before Last Animal Common Ancestor) and LACA (Last Animal Common Ancestor) networks respectively. Both networks display remarkably similar topological scales (Figure 6). LACA contains 1,361 vertices and BLACA contains 1,346 vertices, 1,251 are shared by the two networks, 110 are LACA-specific (possibly gained during the transition to animal multicellularity) and 95 are BLACA-specific vertices (possibly lost during the transition to animal multicellularity). In terms of edges, LACA has 3,959 edges and BLACA has 3,975 edges, 3,529 are shared by the two networks, 430 are LACA specific edges (possibly gained during the transition to animal multicellularity) and 446 are BLACA-specific (possibly lost during the transition to animal multicellularity). (Figure 6). So despite many of the vertices and edges being inherited/shared, we can note that about 8% of vertices and 11% of edges in the LACA network are new.

**Figure 6:**
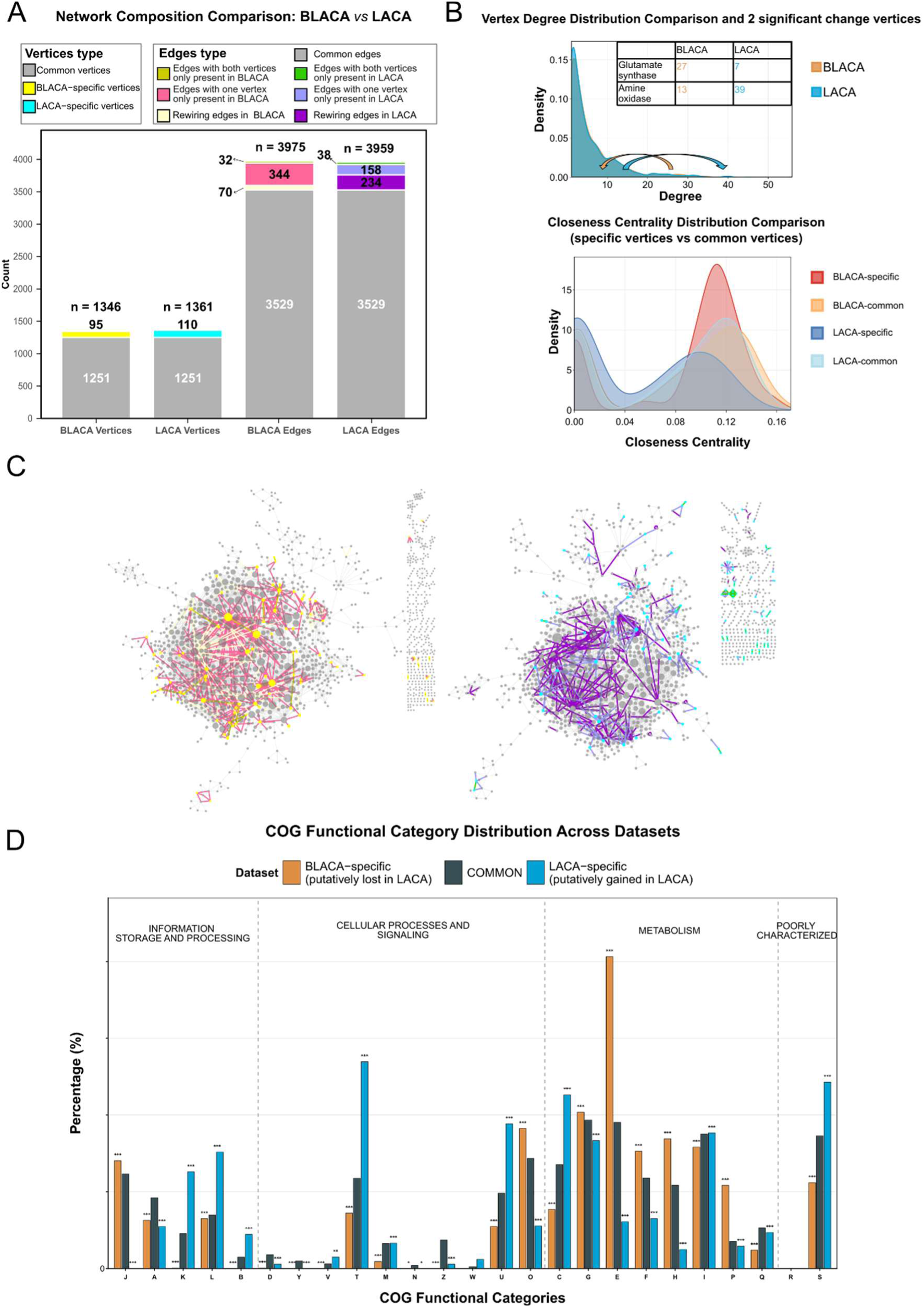
Comparative analysis results of reconstructed ancestral networks BLACA and LACA. **(A)** Network composition comparison. Bar plots show the numbers of common, BLACA-specific, and LACA-specific vertices, as well as edge categories, including edges shared by both networks, edges connected by one or two unique vertices in each network, and rewiring edges (edges with both vertices present but different connectivity between BLACA and LACA). **(B)** Vertex-level topological differences. Top: Density estimation of vertex degree distributions for BLACA and LACA, highlighting two vertices with significant degree changes. Bottom: Closeness centrality distribution separated by vertex categories (specific vs. shared), illustrating differences in centrality structure across the two networks. **(C)** Visualization of network topology. Left: BLACA network highlighting BLACA–specific vertices and rewired connections. Right: LACA network highlighting LACA–specific vertices and rewired edges. Colors correspond to vertex/edge categories defined in panel A. Size of vertices correspond with the closeness centrality. **(D)** Functional enrichment based on COG categories. Distribution of COG functional categories across BLACA-specific (putatively lost in LACA), shared, and LACA-specific (putatively gained in LACA) vertices. Significant over or underrepresentation relative to the common set is indicated (*, **, ***).

When comparing network-specific edges, we found that 77% of BLACA-specific edges (344/446) involve exactly one BLACA-specific vertex, 7% (32/446) involve two BLACA-specific vertices, and only 16% (70/446) are rewiring edges. In comparison, 54% of LACA-specific edges are rewiring edges (234/430), whereas 37% (158/430) involve exactly one LACA-specific vertex, and 9% (38/430) involve two LACA-specific vertices (Figure 6). This suggests that loss of interactions is mainly driven by loss of vertices, while gain of interactions mostly rely on already existing vertices.

Network properties further revealed structural similarities and differences between the BLACA and LACA networks. Across all shared vertices, the distributions of degree and closeness centrality were broadly comparable between the two networks. Consistent with this, Kolmogorov–Smirnov (KS) tests indicated no substantial differences in degree centrality (D = 0.014, p = 1.00) and only a modest difference in closeness centrality (D = 0.082, p < 0.001). However, clear contrasts emerged when focusing on network-specific vertices. BLACA-specific vertices exhibited significantly higher closeness centrality (KS test: D = 0.466, p < 0.001) and were also more densely connected in terms of degree (KS test: D = 0.262, p = 0.002) compared to LACA-specific vertices. Permutation-based significance testing further identified two vertices exhibiting significant changes in degree centrality between the two ancestral networks. RootHOG 664865, annotated as amine oxidase, increased markedly in degree from BLACA (degree = 13) to LACA (degree = 39), whereas rootHOG 885603, annotated as glutamate synthase, showed the opposite trend, decreasing from BLACA (degree = 27) to LACA (degree = 7) (Figure 6).

All vertices were functionally annotated using the COG (Clusters of Orthologous Groups) classification scheme, and the proportional representation of each functional category was quantified. Among the 25 established COG categories, 24 were represented in our dataset; only category R (“General function prediction only”) was absent. To examine functional differences among vertices classes, we compared COG category compositions for BLACA-specific vertices, LACA-specific vertices, and vertices shared between the two reconstructed ancestral networks (Figure 6). Category proportions were calculated independently for each group, allowing differences in functional representation to be assessed across all categories.

BLACA-specific vertices (*i.e.* those vertices present only in the BLACA network) displayed higher proportional representation across multiple metabolic categories, including carbohydrate transport and metabolism (G), amino acid transport and metabolism (E), nucleotide transport and metabolism (F), coenzyme transport and metabolism (H), and inorganic ion transport and metabolism (P). In addition, higher proportions were observed in information storage and processing, particularly translation, ribosomal structure and biogenesis (J), as well as in cellular processes and signaling associated with post translational modification, protein turnover, and chaperones (O).

In contrast, LACA-specific vertices (*i.e.* those present only in the LACA network) showed higher proportional representation in information storage and processing categories related to replication, recombination and repair (L), transcription (K), and chromatin structure and dynamics (B). LACA-specific vertices also exhibited increased proportions in several cellular processes and signaling categories, including defense mechanisms (V), cell wall/membrane/envelope biogenesis (M), intracellular trafficking, secretion and vesicular transport (U), and signal transduction mechanisms (T). In addition to these categories, LACA-specific vertices showed higher representation in the general energy production and conversion category (C), lipid transport and metabolism (I) and in poorly characterized functions (S).

When comparing the two reconstructed ancestral networks overall, some consistent shifts in COG category proportions were observed from BLACA to LACA. Categories that were more prevalent among LACA-specific vertices (K, L, B, V, T, M, U, C, I) increased in proportional representation, whereas categories more prevalent among BLACA-specific vertices (J, O, G, P, E, F, H, P) decreased. The remaining COG categories were represented at lower proportions or showed no consistent directional trend across vertices groups (Figure 6).

Together, these results indicate that functional differences between BLACA and LACA involve coordinated changes across multiple biological processes, spanning translation and metabolism, information processing, signaling, and extracellular or structural functions.

## Discussion

We provided a benchmark of the different algorithms implemented on PhyloSystemX: (a) Dollo’s parsimony and (b) SAMN, a modified version of Sankoff’s algorithm. We found that both methods were overall robust against sparse input data or false positive input data, with Dollo’s parsimony having a better recall and SAMN-conservative having a better precision. Unsurprisingly, without specific perturbations, the lower the number of evolutionary changes across the tree was, the easier it was to infer ancestral networks correctly, and the higher the recall and precision were.

The SAMN we propose here is particularly suited to the inference of ancestral interactions. The existence of an edge relies primarily on the existence of the two vertices carrying it, so if a network does not contain one of the two vertices, it cannot contain the edge. In other words, an edge can be lost as itself, but it can also be lost by the loss of a vertex (Supplementary Materials Figure 2A). If the edge is absent in an extant PPI network where both vertices exist, it brings some information on the phylogenetic distribution of the edge and this extant network should be included in the computation during the inference of ancestral networks. However, if one of the two vertices is missing, it “masks” the phylogenetic information: the edge could have existed or not existed locally before the loss of the vertex in the extant network, and we do not know what was the correct situation (Supplementary Materials Figure 2B-C). In this case, considering the edge “missing” by default could introduce a false-negative signal, and biased the inference toward a decreased recall. On the contrary, considering the leaf as “non-informative” and ignoring it for the computation of this edge increases the recall compared to the classical Sankoff algorithm (Supplementary Materials Figure 2D-E, and Figures 12-15).

When we added up to +25% false-positive edges in leaf networks, we observed only a very small decrease in precision (2-3%). Not discarding these encouraging results, we still want to point out that specific conditions might explain this performance. First, the networks we simulated here have a low density (0.02 in average, for ∼1,000 vertices), that tried to mimic the content of the real networks of the dataset used to infer LACA and BLACA (mean number of vertices: 1,514, mean density: 0.01). So, there is plenty of room to introduce non-existing edges and thus, the probability for a random false-positive edge to appear in enough leaves to spread a false-positive signal of vertical inheritance throughout the tree is low. We could expect that the same type of analyses on networks with a higher density could have more dramatic consequences. Another case is when new edges are added non-randomly to increase the probability of convergent evolution and false-positive coincidence. Somehow, we hypothesize that it is what our “clustered” pattern of evolution does: by preferentially completing triangles, we limit the number of possible edges and therefore increase the potential number of widespread false-positive edges across the inference. This might explain why the precision decreased strongly when we simulated a long and fast evolution (tree length x5, θ=0.01) with the clustered pattern. For all these reasons, we hypothesize that the decrease in precision in case of false-positive input data might sometimes be higher than what we estimated here. Similarly, when we tested the impact of a larger input dataset (more species) on the performance of the algorithms, we observed that both the recall and the precision were improved when using SAMN, whereas the precision dropped significantly when using Dollo parsimony. This illustrates how inference algorithms manage random variation and potential convergent evolution when facing a large dataset. SAMN is suited to face large datasets and less prone to infer false-positive ancestry, but Dollo’s parsimony always interprets convergent evolution as a signal of vertical inheritance and therefore makes more mistakes when facing more input networks (because of more opportunities to detect the same interaction in different networks). This is why, overall, the best solution to obtain high-quality inferences seems to be using the SAMN-conservative with a large input dataset, as we did here for the study of the transition to animal multicellularity.

Precisely, regarding the transition to animal multicellularity, we inferred a substantial conservation of PPI network architectures, combined with some edges rewiring, differential centrality shifts, and functionally biased gains and losses of interactions. These patterns suggest that the foundations of metazoan molecular complexity were laid within a stable ancestral network that was incrementally repurposed through some local reorganization rather than radical restructuring. We can see that the topology of these two ancestral networks are quite similar. Evolutionary innovation at the network level is mainly manifested in: (1) the addition and removal of a limited number of vertices and edges; (2) the reorganization and functional adjustment of existing molecular modules through rewiring mechanisms.

Despite comparable numbers of vertices being gained and lost, these changes were topologically asymmetric. Vertices lost during the BLACA-to-LACA transition tended to occupy more central positions in the network, whereas newly gained vertices were predominantly peripheral. From a network perspective, this imbalance likely reflects differential evolutionary constraints acting on core versus peripheral regions of protein interaction networks. Highly central vertices are deeply embedded in conserved interaction structure and subject to strong purifying selection (Fraser et al. 2002; Hahn and Kern 2005); consequently, when their ancestral functions become incompatible with emerging biological organization, evolutionary change is more likely to occur through selective loss or functional downregulation rather than gradual modification. In contrast, peripheral network regions provide greater flexibility for the integration of novel components with limited impact on global network organization (Zhang et al. 2015).

Distinct modes of edges/interactions turnover further reinforce this interpretation. Lost interactions were primarily associated with edges involving vertices present only in BLACA, indicating genuine vertex-level loss rather than simple rewiring. By contrast, the majority of interactions gained in LACA arose through rewiring among vertices conserved between the two ancestral networks. This pattern suggests that the emergence of the ancestral animal interactome relied predominantly on reorganization of existing molecular components rather than on the extensive introduction of novel proteins. Network rewiring among conserved elements has been proposed as a major driver of functional innovation, allowing diversification while preserving ancestral network backbones and minimizing deleterious pleiotropic effects (Babu et al. 2004; Shou et al. 2011).

From a functional perspective, the preferential loss of centrally positioned vertices enriched in metabolic processes aligns with the biological transition to multicellularity. In unicellular organisms, metabolic networks must be highly integrated to sustain autonomous growth, resulting in metabolic enzymes frequently occupying central positions within interaction networks (Jeong et al. 2000; Pfeiffer et al. 2001). The loss or reduced centrality of such metabolic hubs during the BLACA-to-LACA transition possibly reflects a shift toward a more hierarchically regulated metabolic regime. Unlike unicellular organisms where metabolic enzymes occupy central, essential positions (He and Zhang 2006), early metazoans transitioned to systemic metabolic regulation and tissue-level division of labor (Pavlicev et al. 2024), effectively relaxing the selective constraints on maintaining cell-autonomous metabolic cores. In parallel, vertices gained during the BLACA-to-LACA transition were enriched in functions related to cellular processes, signaling, and information storage and processing, including signal transduction, intracellular trafficking, transcriptional regulation, and chromatin-associated mechanisms. These functions are central to multicellular coordination, enabling communication between cells and the regulation of differentiated cellular states (Levine and Tjian 2003; King 2004; King et al. 2008; Sebé-Pedrós et al. 2016).

Centrality shifts observed for individual metabolic enzymes further illustrate how metabolic functions were selectively remodeled rather than uniformly diminished. The increased degree centrality of amine oxidase in LACA suggests tighter integration of this enzyme into the ancestral animal interactome. Amine oxidases participate in the metabolism and detoxification of biogenic amines and influence redox balance and reactive oxygen species production, processes that can act as signaling cues (Agostinelli et al. 2004; Toninello et al. 2006; Finkel 2011). Enhanced connectivity of this enzyme may therefore reflect an emerging coupling between metabolic state and regulatory signaling, a feature increasingly recognized as important for coordinating cell behavior across tissues during early animal evolution (Grau-Bové et al. 2015).

In contrast, the marked reduction in centrality of glutamate synthase from BLACA to LACA is consistent with a decreased reliance on tightly integrated de novo biosynthetic pathways. Glutamate synthase plays a central role in nitrogen assimilation and amino acid biosynthesis in unicellular organisms and microorganisms (van Heeswijk et al. 2013), where endogenous synthesis is critical for survival in diverse ecological niches. In these organisms, such enzymes function as high-degree hubs that maintain the integration of the metabolic network (Jeong et al. 2000). In animals, however, metabolic homeostasis increasingly depends on dietary inputs, tissue specialization, and systemic regulation, reducing the need for such enzymes to function as central hubs within cellular interaction networks (DeLong et al. 2010).

Taken together, our results indicate that the evolution of animal multicellularity was accompanied by a selective remodeling of ancestral interaction networks, characterized by a relative weakening of central metabolic hubs and a peripheral expansion of regulatory, signaling, and structural components.

This pattern supports a model in which early animals retained a highly conserved molecular core while losing a subset of central, metabolism-related vertices and their associated interactions. Concurrently, functions associated with intercellular coordination, division of labor, and organism-level integration expanded toward the network periphery, with new interactions emerging in large numbers through the rewiring of conserved network components.

Such network-level reorganization provides a mechanistic framework for understanding how multicellular complexity arose through the gradual evolutionary modification of pre-existing cellular systems, rather than through radical molecular innovation (Suga et al. 2013; Sebé-Pedrós et al. 2017).

## Conclusion

With the proposition of PhyloSystemX, we hope to encourage the use of biological networks as a new type of input for evolutionary analyses. Historically, the first tools inferring ancestral networks have been proposed at a time when data was not as accessible as it is now (Patro et al. 2012; Patro and Kingsford 2013); for instance, one can find public access databases proposing protein-protein networks for a wide range of species, such as STRING (Szklarczyk et al. 2023) that massively grew between 2012 and 2026 (number of proteins x20, number of species x10, number of interactions x100, according to https://string-db.org/cgi/access?footer_active_subpage=archive), and the same is true for orthology/homology relationships, with for example OMA (Altenhoff et al. 2024) that started in 2016 (https://omabrowser.org/oma/archives/). Therefore, all inputs required by PhyloSystemX and similar tools are easily available today.

Importantly, since PhyloSystemX only uses very general parsimony assumptions, it can be applied to various types of networks including gene co-expression networks, gene regulatory networks (with directed edges) and many others. The results emerging from the benchmark presented here suggest using preferentially the SAMN inference algorithm in combination of a large input dataset, to increase recall and precision. We used this approach to study the evolution of interactions around the emergence of animal multicellularity, and we obtained results that are consistent with previous literature on the topic, while proposing new evolutionary insights on the patterns that underly network rewiring during major transitions.

We hope this tool and its successors will participate in the development of an “evolutionary systems biology” (Bapteste and Huneman 2018) that will help us to understand how interactions shaped progressively the fascinating machineries we can observe today. The version of PhyloSystemX presented here focuses on large-scale homology groups, but future versions may handle more complicated evolutionary scenarios, accounting for horizontal gene transfer and/or complex gene duplication histories.

## Data availability statement

The data underlying this article are available in Zenodo at https://dx.doi.org/10.5281/zenodo.24691823. The tool PhyloSystemX is available at https://github.com/hugo-bonnefous/PhyloSystemX (release v1.0.0).

## Acknowledgments

We thank Charles Bernard for the development of a functional version of the Dollo parsimony inference in a previous tool. And we thank Núria Ros i Rocher for insightful discussions on the biological interpretation of the differences between the BLACA and LACA networks.

This work was supported by the Ecole Normale Supérieure Paris-Saclay CDSN awarded to Hugo Bonnefous, the Fondation pour la Recherche Médicale fellowship FDT202404018239 awarded to Hugo Bonnefous, and by the Human Frontier Science Program Research Grant RGP004/2023 (doi.org/10.52044/HFSP.RGP0042023.pc.gr.168590) awarded to Anne-Ruxandra Carvunis, Erich Bornberg-Bauer and Christine Brun. Yu Zhang was supported by a PhD scholarship from the China Scholarship Council (Grant No. 202406870021) and additional doctoral funding (ASDB) from Sorbonne Université. Mary O’Connell acknowledges the Leverhulme Trust, for her personal fellowship to contribute to this work RF-2024-492.

Mary J O’Connell holds the position of Senior Editor for Molecular Biology and Evolution and has not peer reviewed or made any editorial decisions for this paper. The authors declare no conflicts of interest.

## Notes

https://dx.doi.org/10.5281/zenodo.24691823

https://github.com/hugo-bonnefous/PhyloSystemX

### Competing Interest Statement

The authors have declared no competing interest.

