## Supplementary figures for "Inferring ancestral interaction networks along a phylogeny with the PhyloSystemX tool brings new lights on the transition to animal multicellularity"


CONTENT:

Supplementary Materials, **Figures 1 to 18**:

In this document.

Supplementary Materials, **Data**:

https://dx.doi.org/10.5281/zenodo.24691823

Supplementary Materials, **PhyloSystemX tool**:

https://github.com/hugo-bonnefous/PhyloSystemX (release v1.0.0)

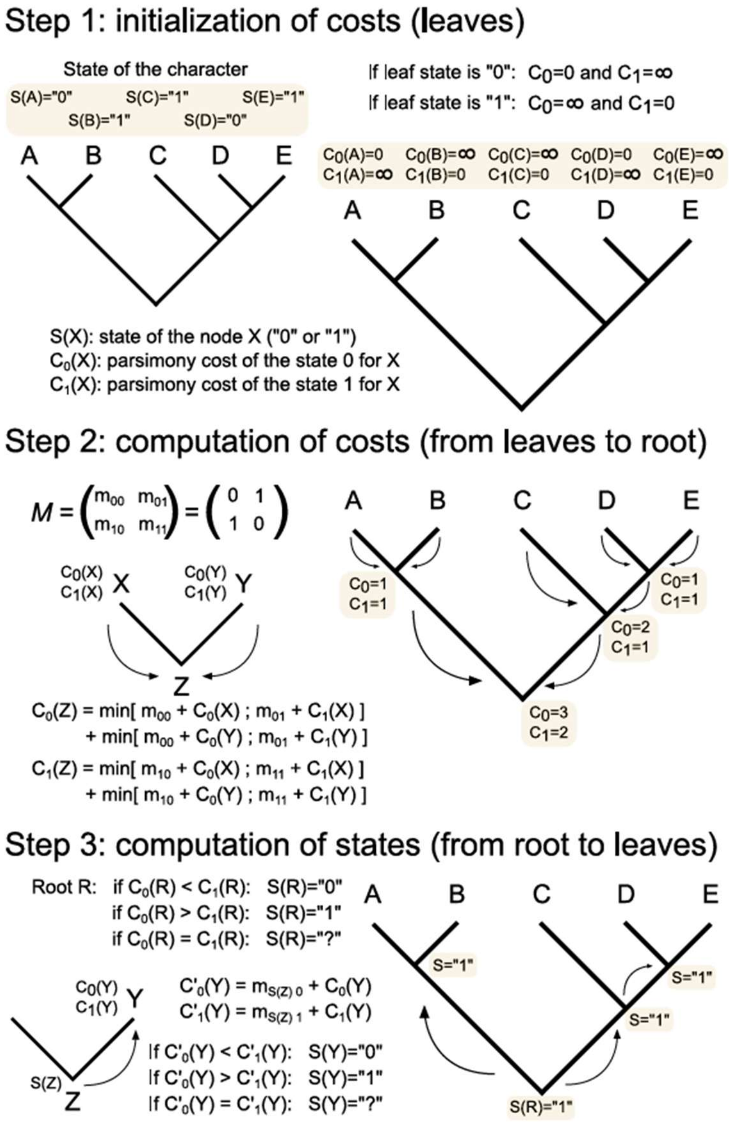


**Supplementary Materials, Figure 1: Presentation of the Sankoff’s algorithm (in its original version).** For a given leaf distribution of a character with two states (“0” and “1”), the algorithm first traverses the tree from leaves to root and computes for each internal node Z the minimal cost to reach child nodes from a local state “0” (this cost is named $C_0[Z]$) and from a local state “1” ($C_1[Z]$). To do so, it uses information available for direct child nodes (previously computed costs) and a transition matrix M (transition costs). In this example, a change costs 1 whatever the direction, and no change costs 0; the coefficient $m_{01}$ indicates the cost from the state “0” to the state “1”. Then, when attaining the root, the algorithm decides the root state by choosing the minimal cost between states “0” and “1” for the root. It might not be decided in case of a draw. Then, the algorithm traverses the tree from root to leaves to decide states of internal nodes, using the state of their parent node as supplementary information (if available, otherwise the process is the same as for the root). In the end, a state could be decided for every internal node of the tree (some could remain uncertain).

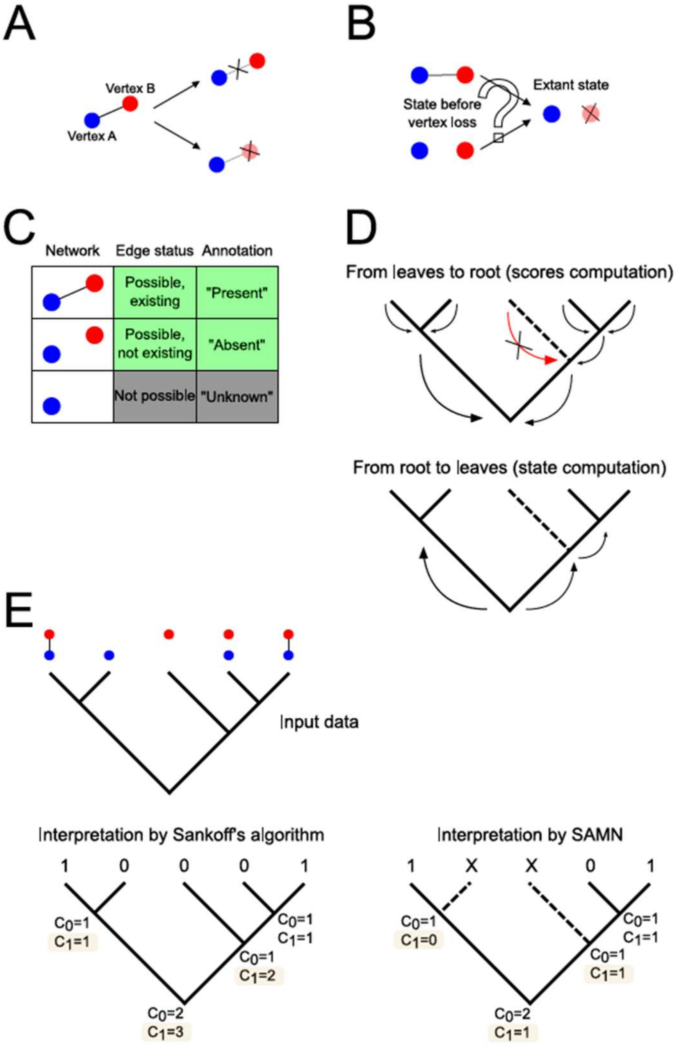


**Supplementary Materials, Figure 2: Rationale of the SAMN (Sankoff’s Algorithm Modified for Networks).** The SAMN is specifically justified by the analysis of networks because of the dependency of edges on vertices. **(A)** Losing an edge can occur either by losing the edge itself (while conserving the vertices), or by losing at least one vertex. **(B)** When a vertex has been lost, this loss “hides” whether the edge existed or not before. There is no way to know. **(C)** Therefore, “no edge, while both vertices” and “no edge because at least one vertex disappeared” do not contain the same information: the first case brings knowledge on edge distribution among leaves, the second one does not. The SAMN annotates this information accordingly. **(D)** When a leaf has the annotation “unknown” for an edge, it is simply ignored for the computation by the SAMN (the dashed branch indicates such a leaf; the red arrow indicates what the Sankoff’s algorithm would consider in the computation, that the SAMN does not. Other arrows are considered by both algorithms. Arrows refer to computations as described in Supplementary Material, Figure 1). **(E)** Differential interpretation of the same input by Sankoff’s algorithm and SAMN (computation step 2: from leaves to root). Distinguishable results are highlighted in brown. Overall, SAMN avoids the dilution of the “state 1” signal, by not assigning false negative “state 0” to “unknown” data.

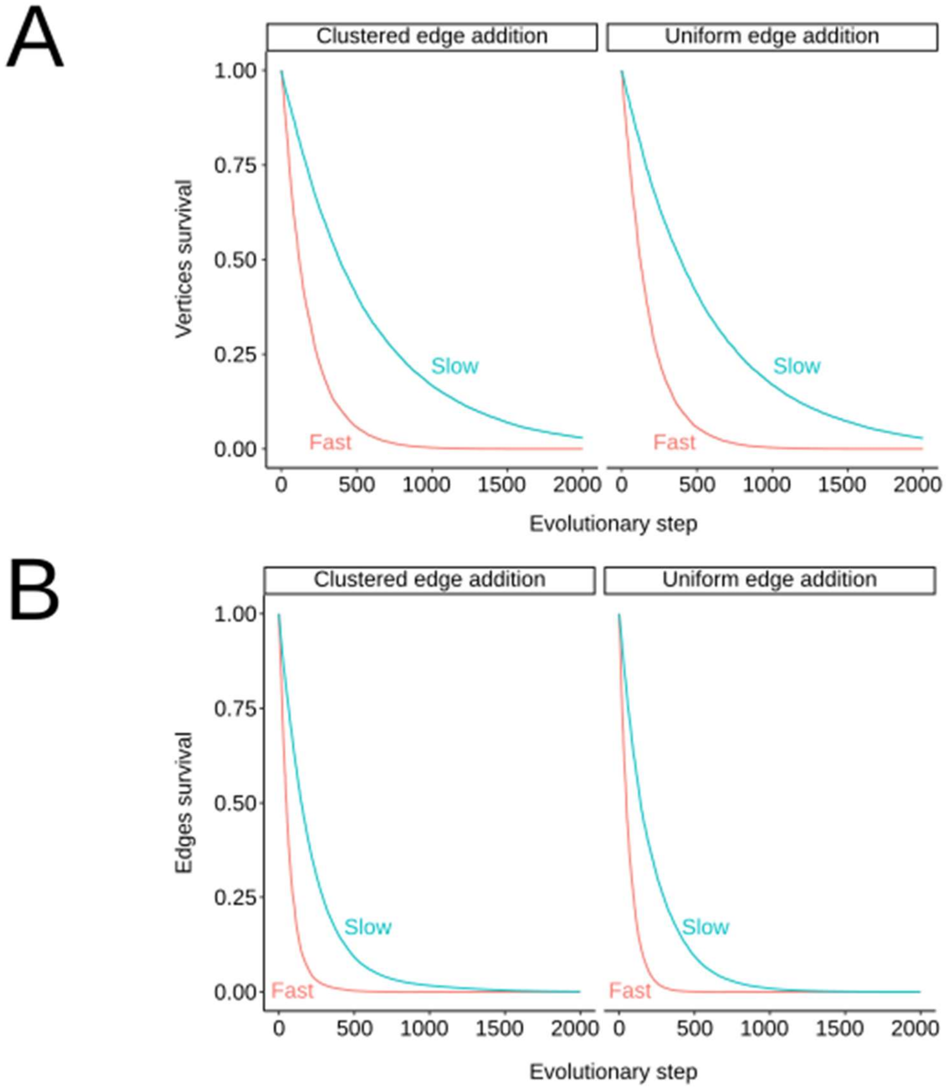


**<u>Supplementary Materials, Figure 3:</u> Survival analysis of vertices and edges in simulation conditions.** We simulated the evolution of networks and monitored the proportion of vertices (A) and edges (B) of the initial network that still exist after a given number of evolutionary steps. Curves represent the mean values obtained over 100 simulations, and shaded areas around the curves represent the associated standard error of the mean. The observable decays justify the chosen names of “slower” ($\theta=0.001$) and “faster” ($\theta=0.01$) evolution related to the Ornstein-Uhlenbeck process parametrization. As expected, the way edges are added does not influence the decays (only the quantitative turnover is involved).

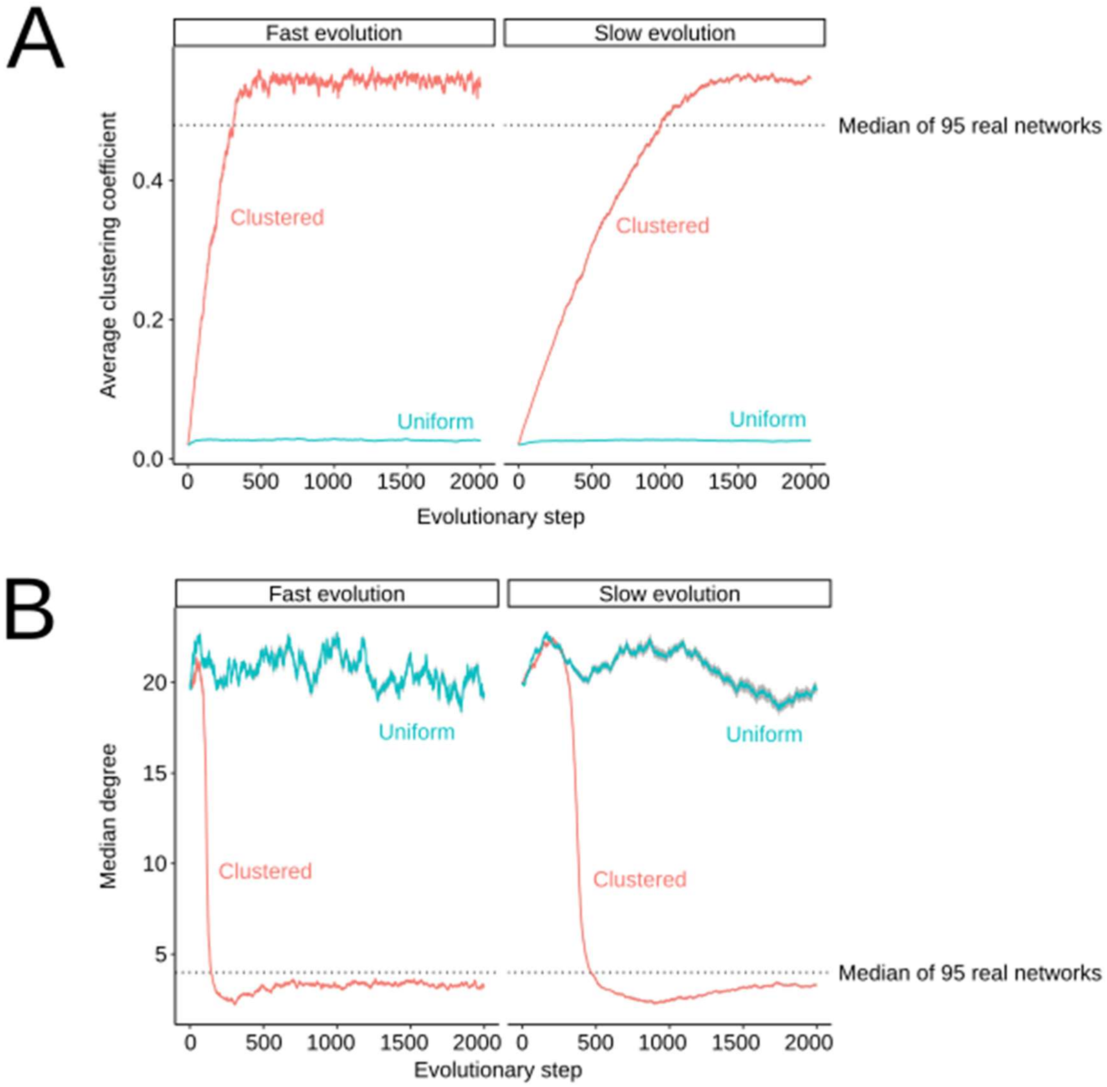


**<u>Supplementary Materials, Figure 4:</u> Convergence analysis of network parameters in simulation conditions.** We simulated the evolution of networks and monitored the evolution of the average clustering coefficient (A) and the median degree (B) during 2,000 evolutionary steps. Curves represent the mean values obtained over 100 simulations, and shaded areas around the curves represent the associated standard error of the mean. The average values of both parameters in real networks (indicated as horizontal lines) resembles more the ones obtained in the “clustered” condition than in the “uniform” condition, thus motivating a preferential use of the clustered condition for further analyses. Both parameters have converged after 1,000 steps, so we used this evolution length to pre-evolve networks at the root of trees during following simulations.

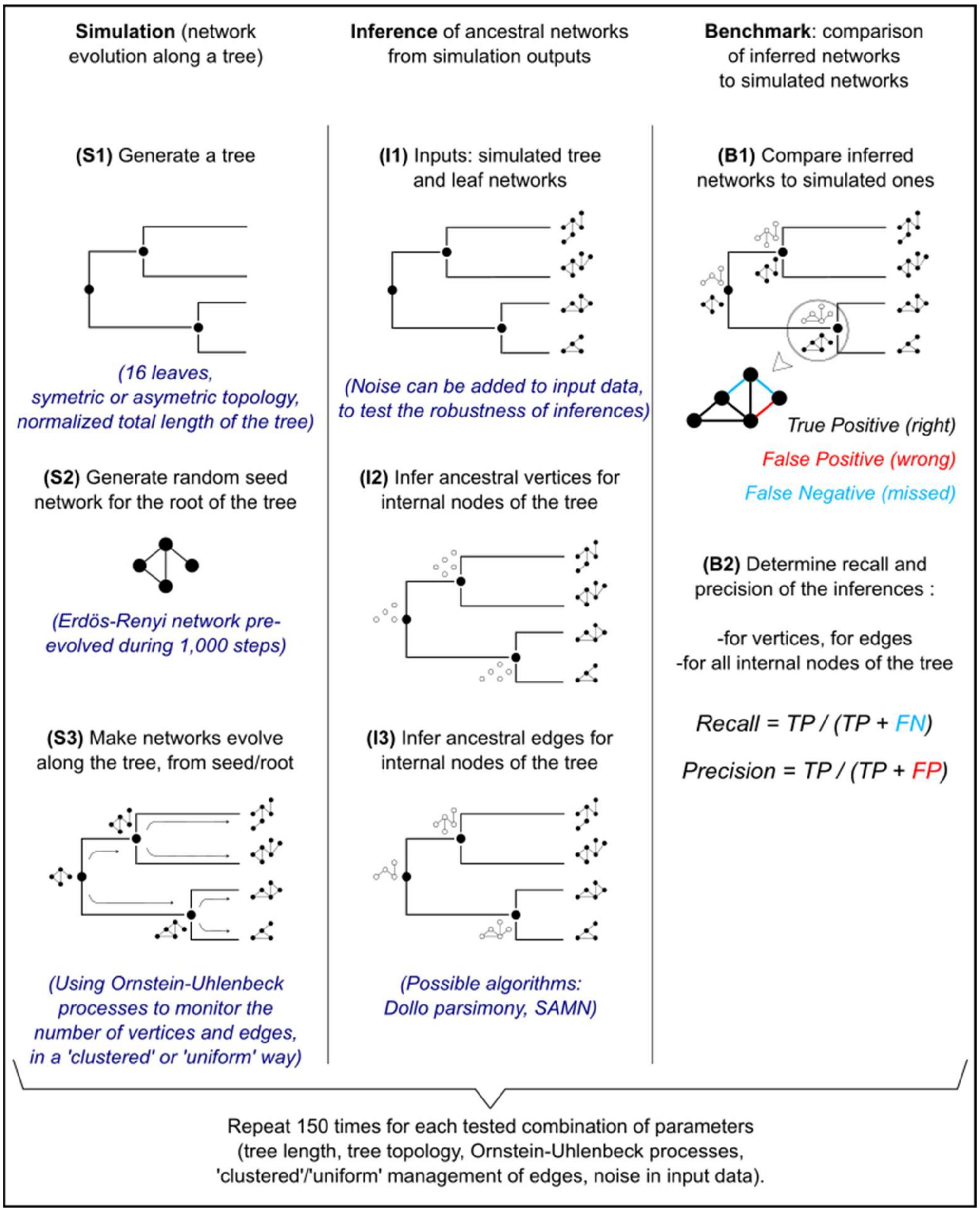



**Supplementary Materials, Figure 5: Synthetic overview of the benchmark protocol.** Phylogenetic trees are generated *in silico* and serve as support for the simulated evolution of interaction networks. For a given simulation, the phylogenetic tree and obtained leaf networks are used as inputs for tested inference algorithms. After the inference, inferred ancestral networks are compared to simulated ancestral networks (used as a reference), and we computed the recall and precision of the inferences.

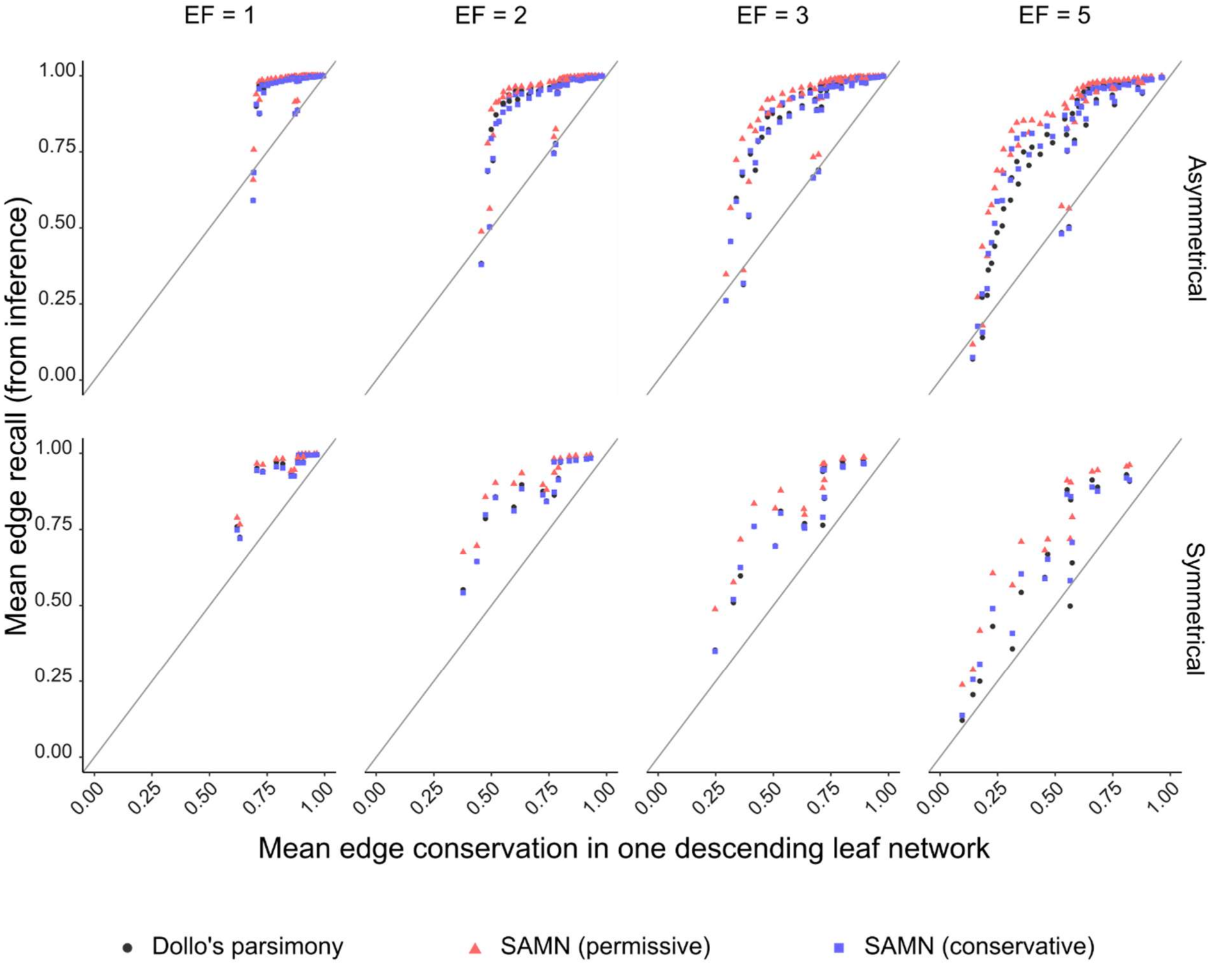


**<u>Supplementary Materials, Figure 6:</u> Recall for ancestral networks (internal nodes of the tree), compared to average conservation of edges between those nodes and their leaves.** Each data point represents the network at a given internal node of the phylogenetic tree. X and Y coordinates of each point average the results of 150 independent simulations with a given set of conditions (tree topology and tree length, that are separated here, but also slower/faster and uniform/clustered parametrization of evolution simulation, that are not separated in the figure). In other words, data points represented here are those from Figure 1 and Supplementary Materials Figure 7, using another X-axis. X-axis represents in average the proportion of edges of the network that can be found in one of its descending networks (at a leaf of the tree) in a one-to-one comparison. The curve $Y=X$ is drawn here as a visual reference. For a given internal node of the tree, the recall obtained for the ancestral network tends to be higher than the average conservation of interactions in a descending leaf network (top-left position of dots, compared to the $Y=X$ reference curve). This illustrates that the inference algorithms successfully aggregated information across different leaves to infer ancestral networks.

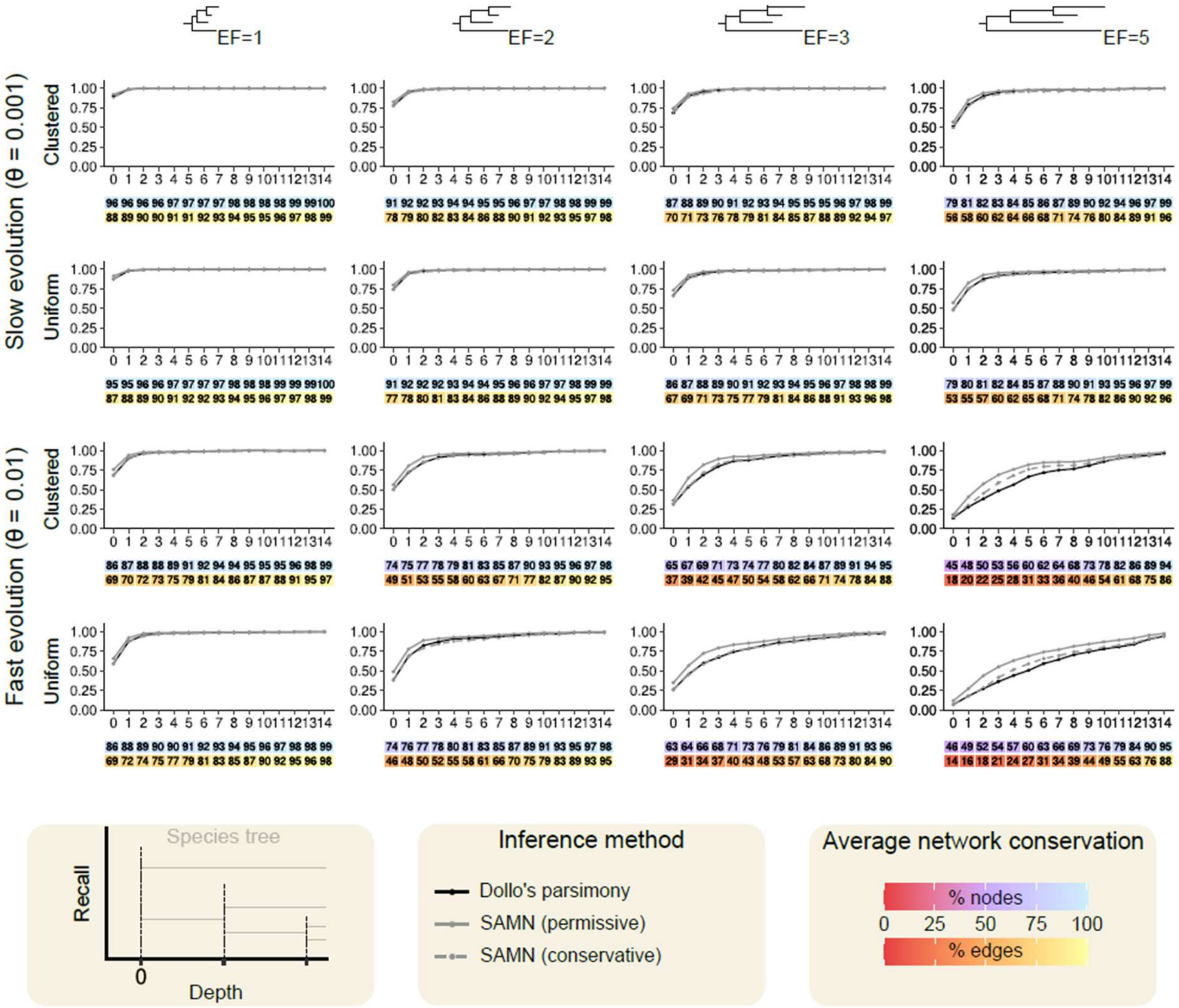



**Supplementary Materials, Figure 7: Recall of the three methods against various evolutionary conditions (for asymmetrical trees).** The varying parameters are the speed of evolution (faster or slower), the pattern of edge evolution (clustered or uniform) and the tree length (x1, x2, x3 or x5). Each point represents the average of 150 independent simulations. Error bars show the standard error of the mean.

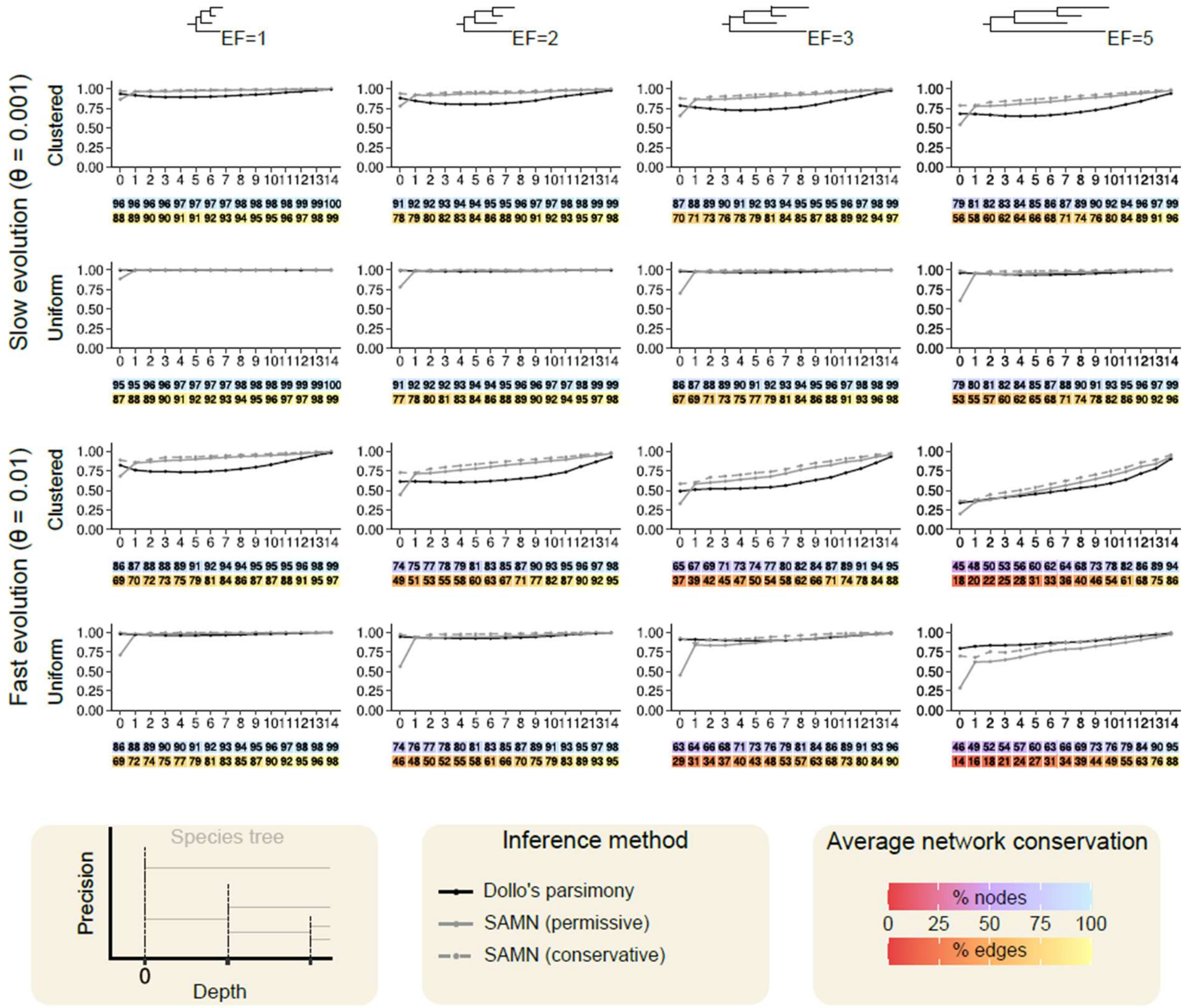


**Supplementary Materials, Figure 8: Precision of the three methods against various evolutionary conditions (for asymmetrical trees).** The varying parameters are the speed of evolution (faster or slower), the pattern of edge evolution (clustered or uniform) and the tree length (x1, x2, x3 or x5). Each point represents the average of 150 independent simulations. Error bars show the standard error of the mean.

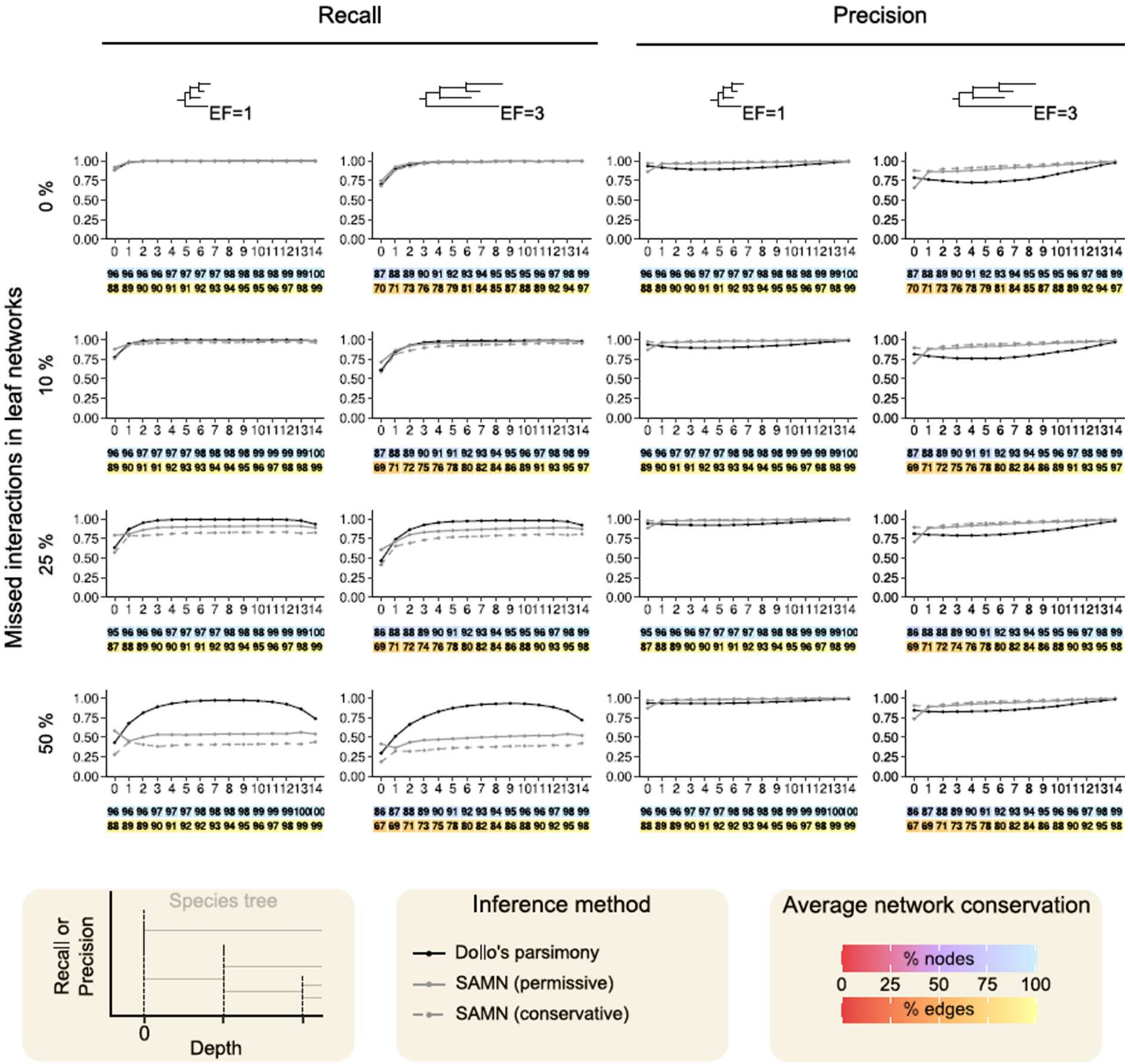


**Supplementary Materials, Figure 9: Recall and precision of the three methods against sparse input data: edge loss (for asymmetrical trees).** The varying parameters are the proportion of missed edges (0%, 10%, 25% or 50%) and the tree length (x1 or x3). Evolution is parametrized as slower and clustered. Each point represents the average of 150 independent simulations. Error bars show the standard error of the mean.

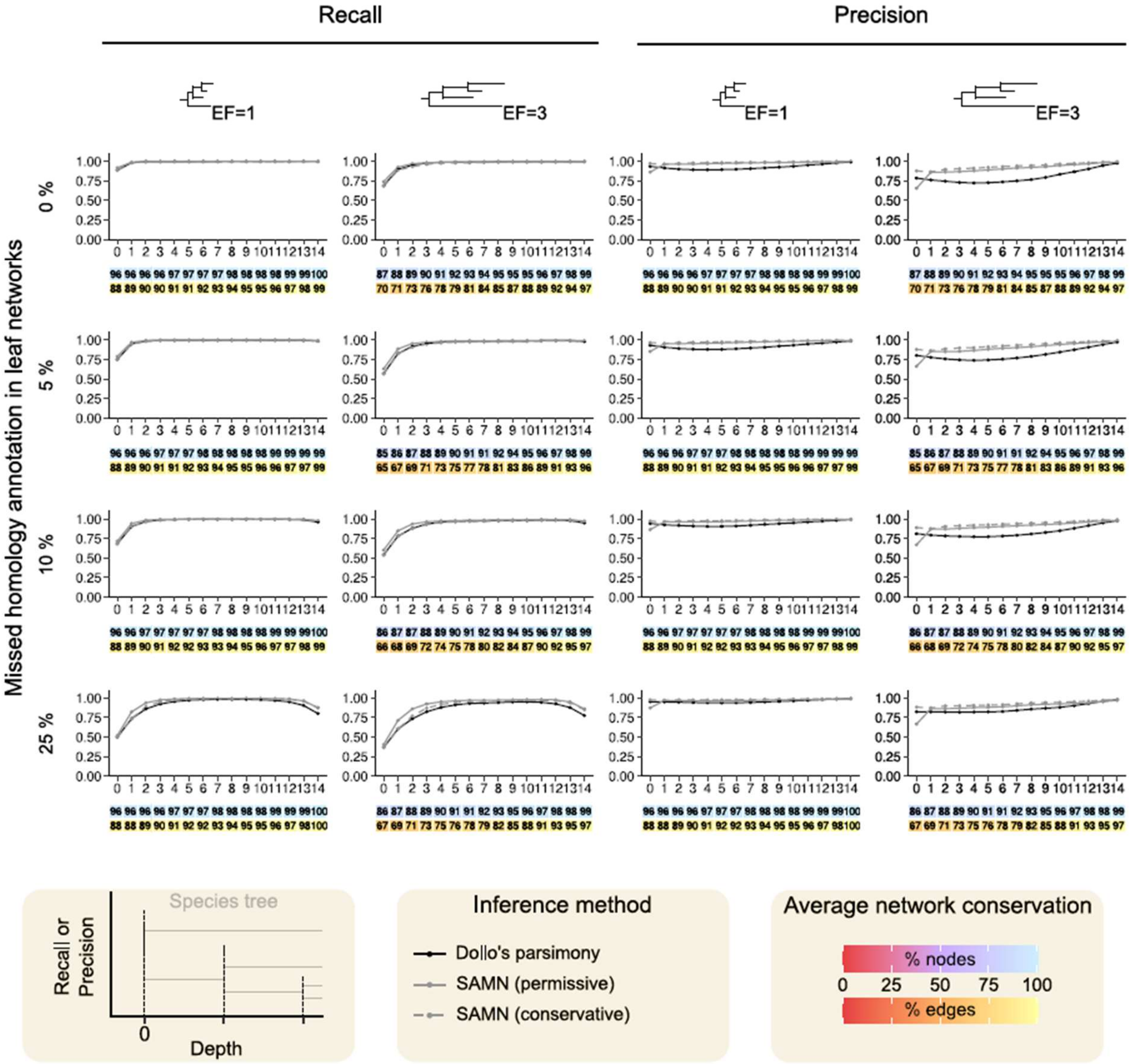


**Supplementary Materials, Figure 10: Recall and precision of the three methods against sparse input data: missed homology (for asymmetrical trees).** The varying parameters are the proportion of missed homology/vertices (0%, 5%, 10% or 25%) and the tree length (x1 or x3). Evolution is parametrized as slower and clustered. Each point represents the average of 150 independent simulations. Error bars show the standard error of the mean.

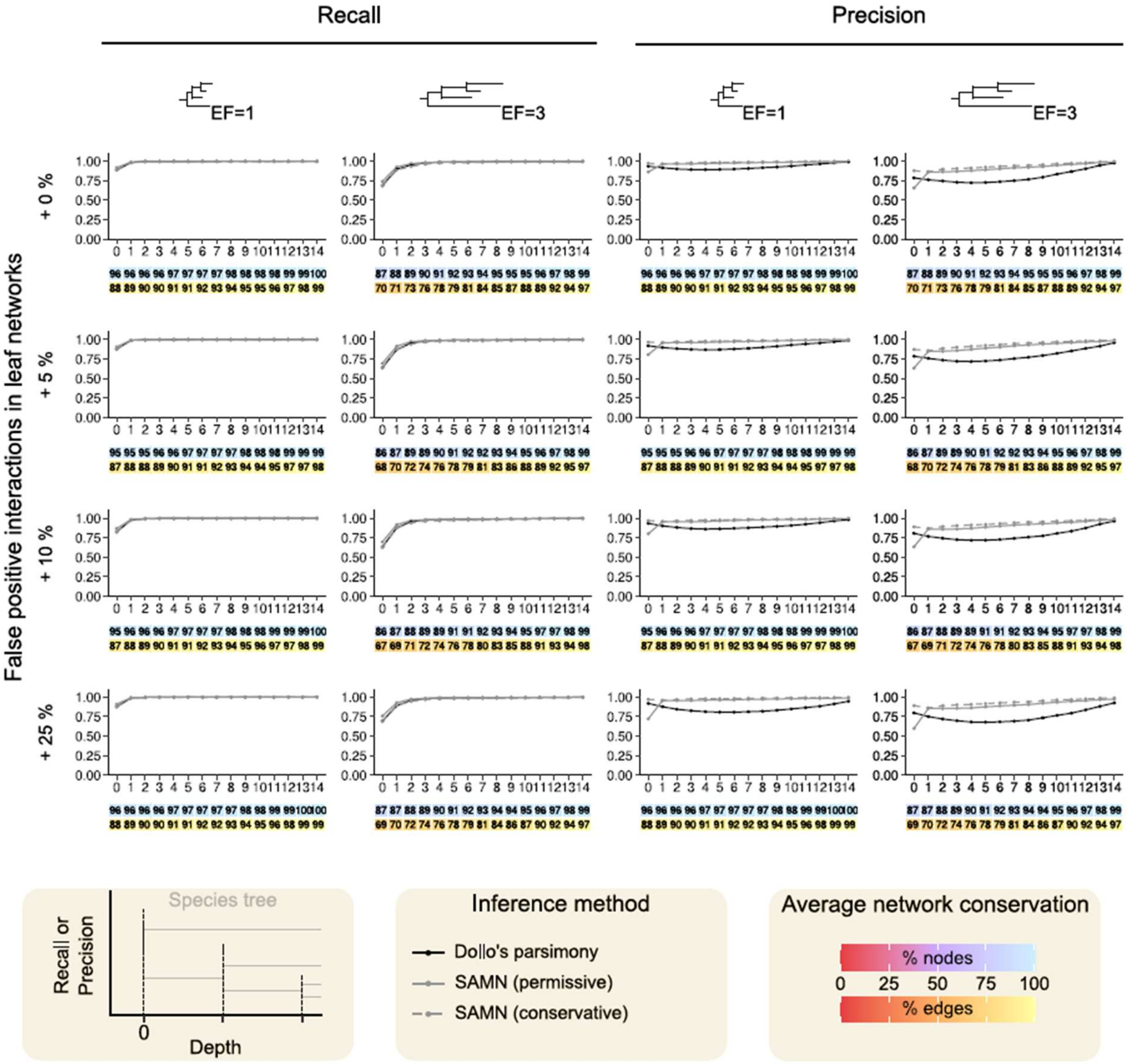


**Supplementary Materials, Figure 11: Recall and precision of the three methods against false-positive input data: edge gain (for asymmetrical trees).** The varying parameters are the proportion of supplementary false-positive edges (0%, 5%, 10% or 25%) and the tree length (x1 or x3). Evolution is parametrized as slower and clustered. Each point represents the average of 150 independent simulations. Error bars show the standard error of the mean.

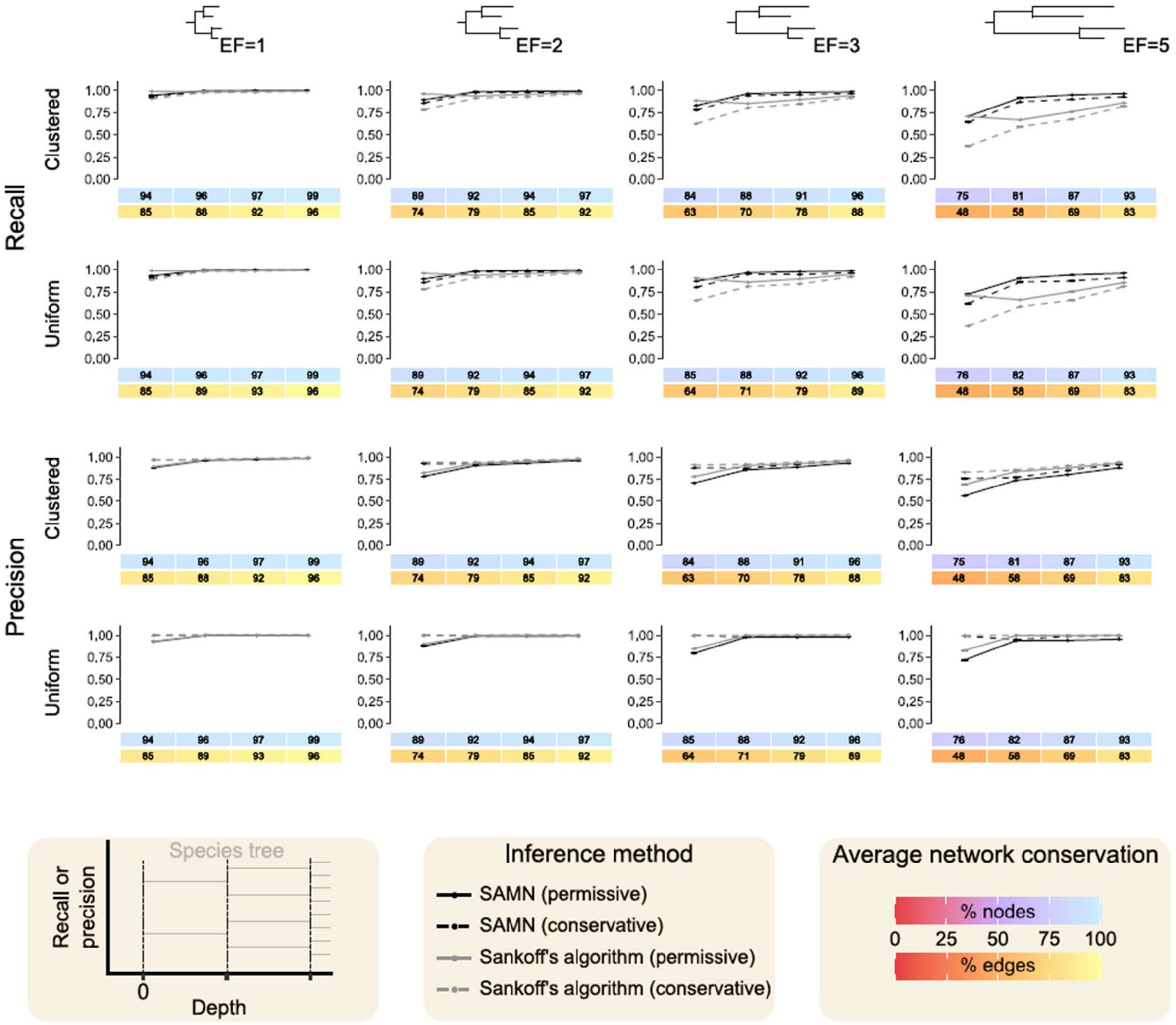


**<u>Supplementary Materials, Figure 12:</u> Recall and precision of the Sankoff’s algorithm and the SAMN against various evolutionary conditions (for symmetrical trees).** The varying parameters are the pattern of edge evolution (clustered or uniform) and the tree length (x1, x2, x3 or x5). Evolution is parametrized as slower. Each point represents the average of 150 independent simulations. Error bars show the standard error of the mean.

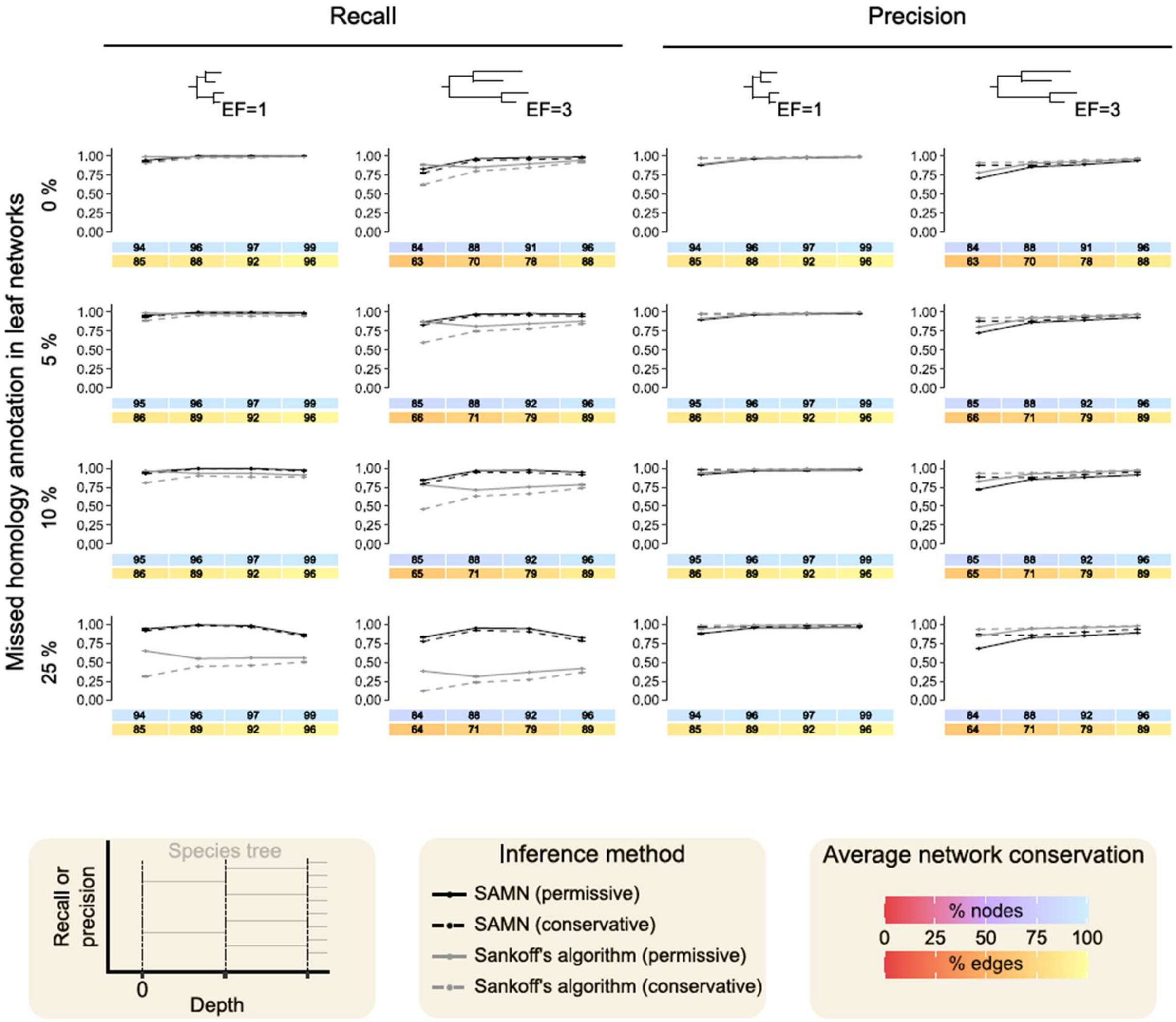


**Supplementary Materials, Figure 13: Recall and precision of the Sankoff’s algorithm and the SAMN against sparse input data: missed homology (for symmetrical trees).** The varying parameters are the proportion of missed homology/vertices (0%, 5%, 10% or 25%) and the tree length (x1 or x3). Evolution is parametrized as slower and clustered. Each point represents the average of 150 independent simulations. Error bars show the standard error of the mean.

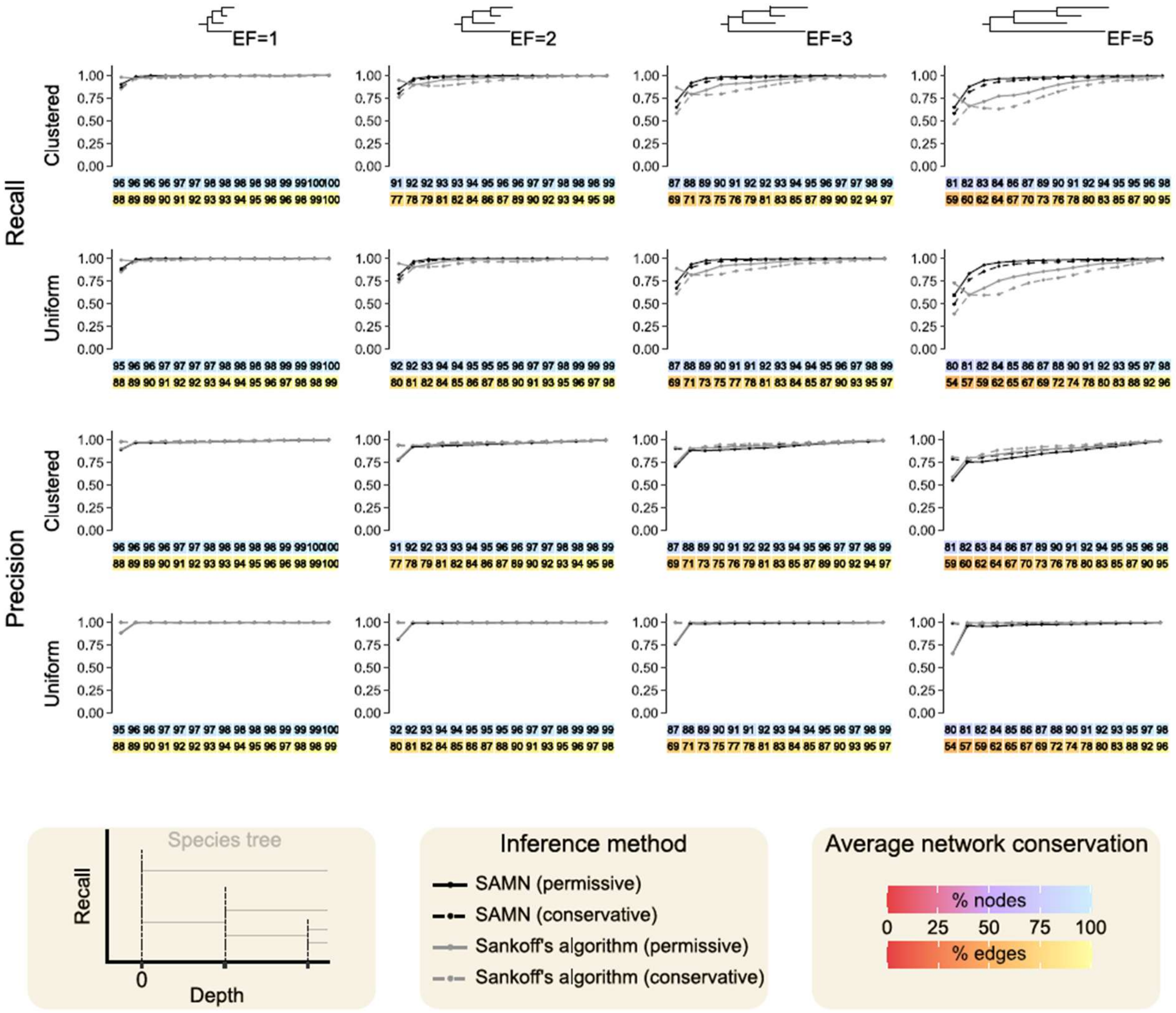


**Supplementary Materials, Figure 14: Recall and precision of the Sankoff’s algorithm and the SAMN against various evolutionary conditions (for asymmetrical trees).** The varying parameters are the pattern of edge evolution (clustered or uniform) and the tree length (x1, x2, x3 or x5). Evolution is parametrized as slower. Each point represents the average of 150 independent simulations. Error bars show the standard error of the mean.

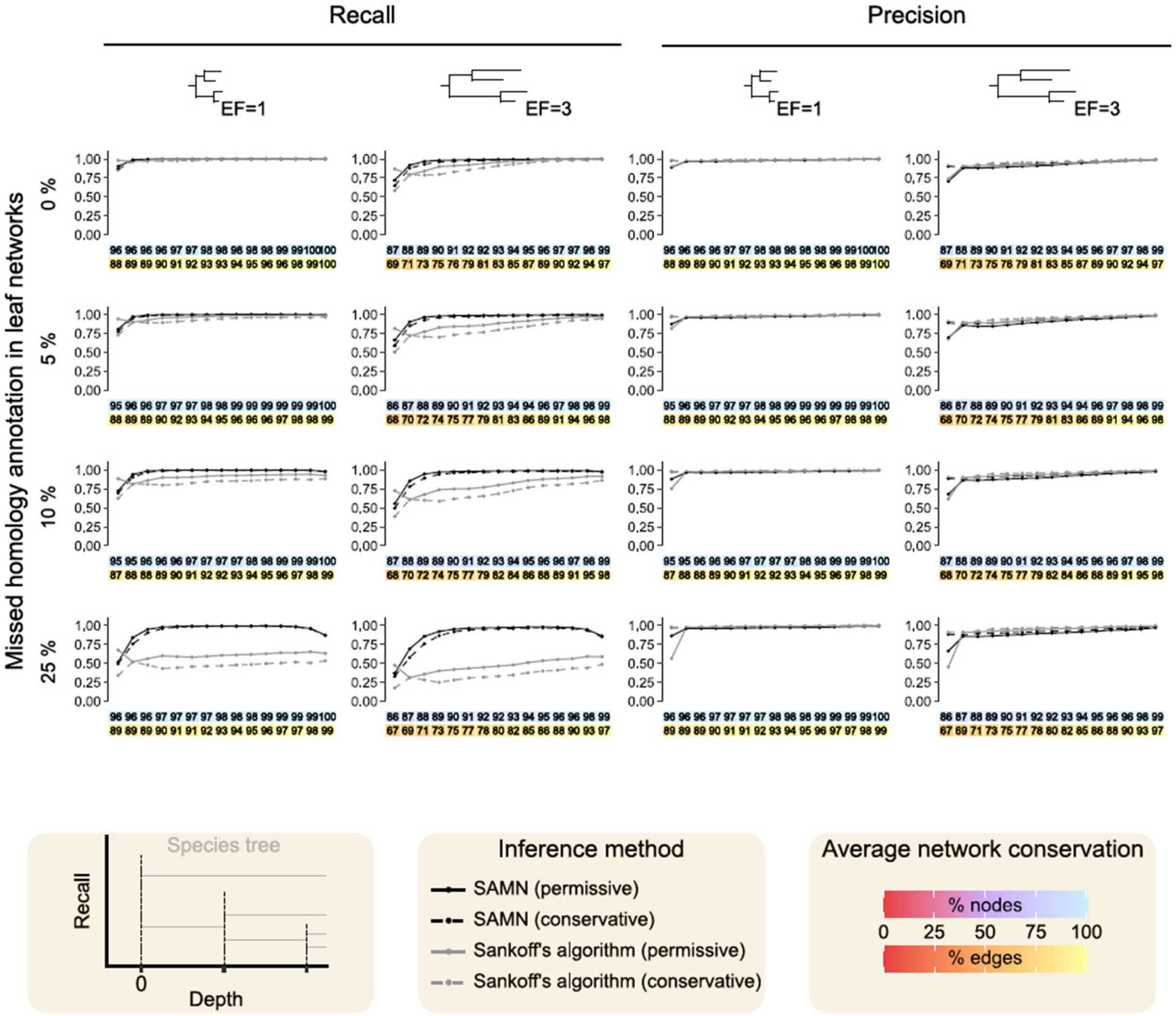


**Supplementary Materials, Figure 15: Recall and precision of the Sankoff’s algorithm and the SAMN against sparse input data: missed homology (for asymmetrical trees).** The varying parameters are the proportion of missed homology/vertices (0%, 5%, 10% or 25%) and the tree length (x1 or x3). Evolution is parametrized as slower and clustered. Each point represents the average of 150 independent simulations. Error bars show the standard error of the mean.

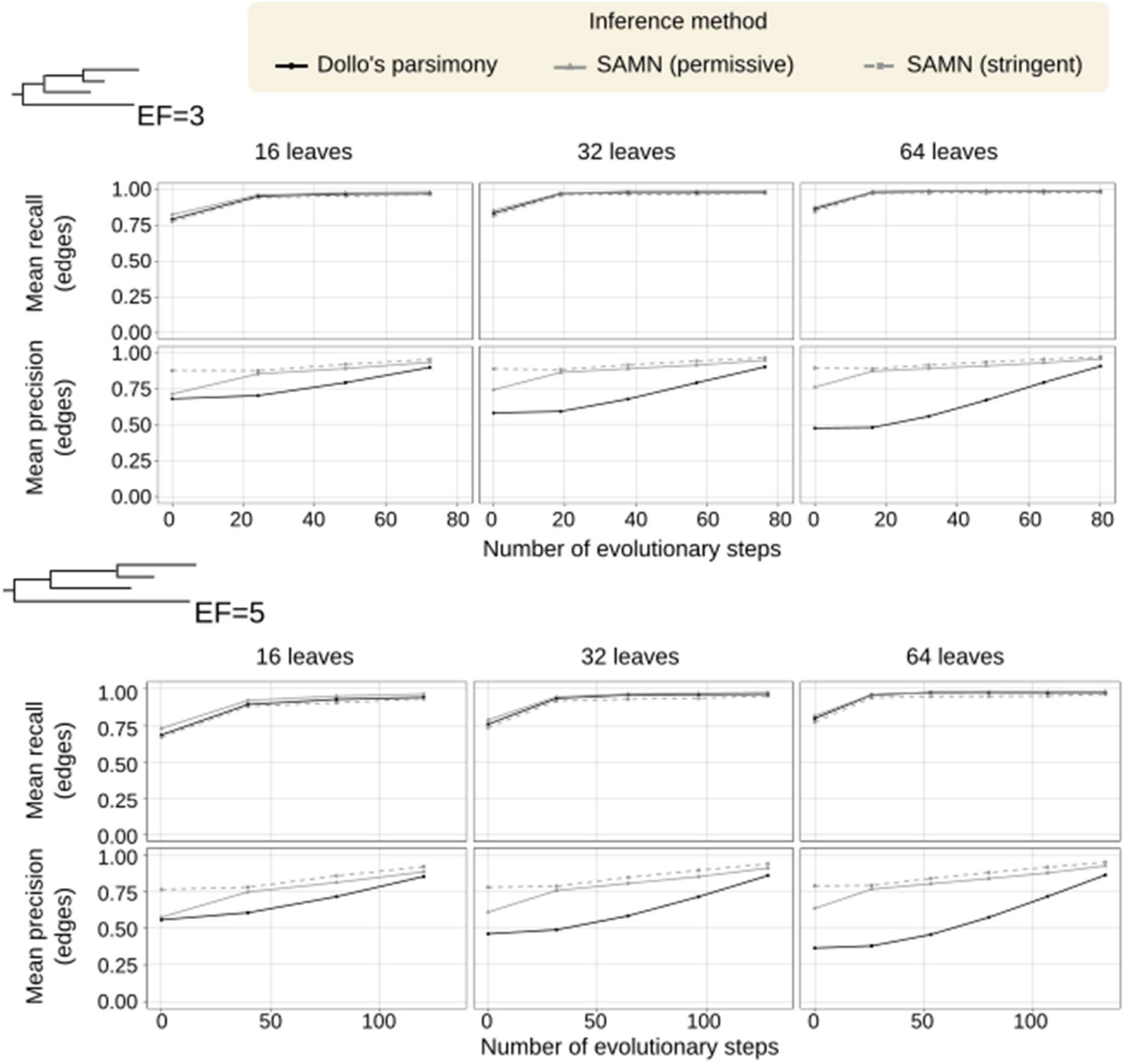


**<u>Supplementary Materials, Figure 16:</u> Recall and precision of the three methods against the number of input networks (for symmetrical trees).** The varying parameters are the number of leaves in the input tree (16, 32 or 64) and the tree length (corresponding to EF x3 or x5 of previous analyses). Evolution is parametrized as slower and clustered, and X-axis represents the number of evolutionary steps that happened since the root of the tree. Each point represents the average of 150 independent simulations (averaged for both X-axis and Y-axis). Error bars show the standard error of the mean.

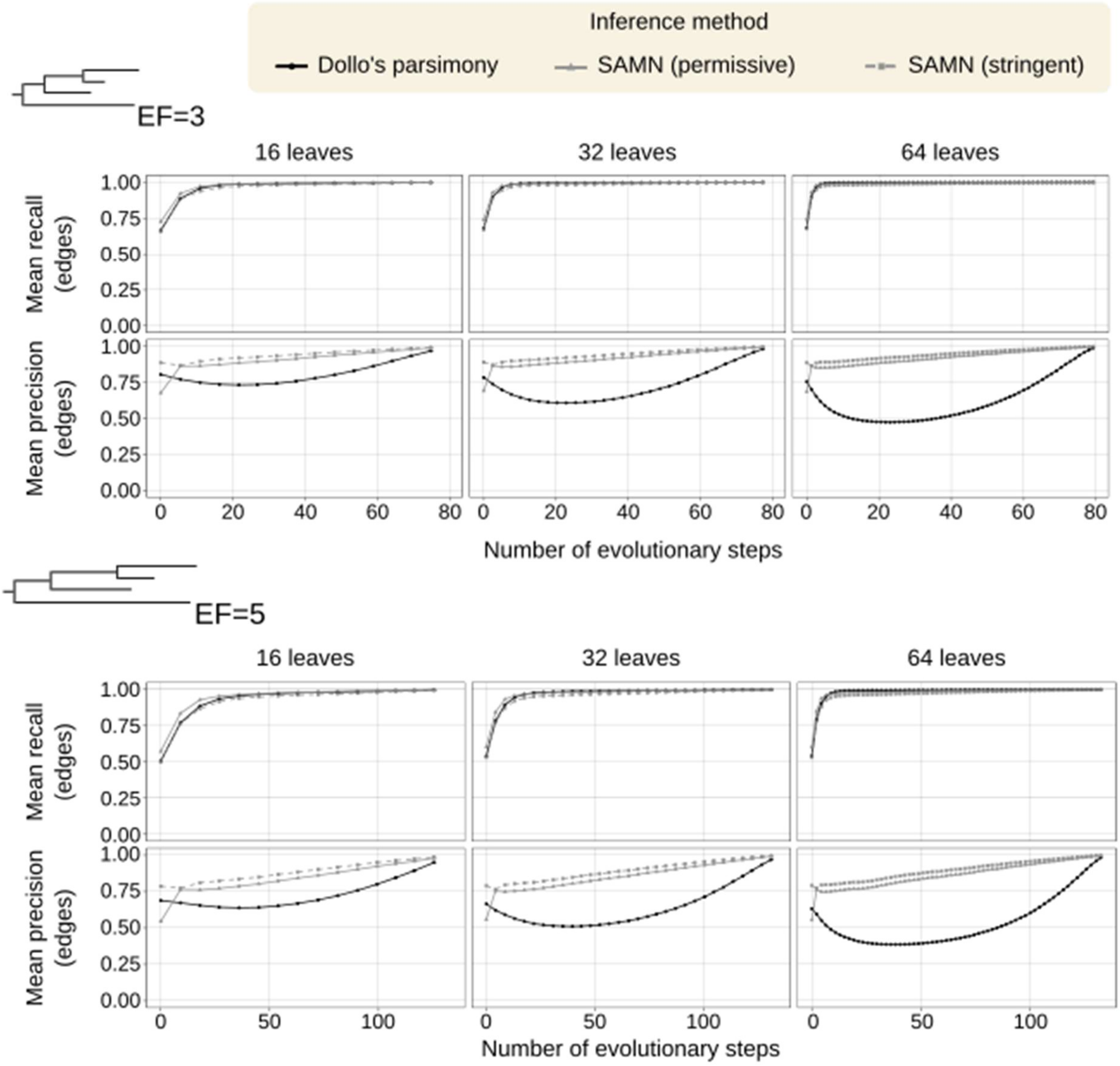



**<u>Supplementary Materials, Figure 17:</u> Recall and precision of the three methods against the number of input networks (for pectinate trees).** The varying parameters are the number of leaves in the input tree (16, 32 or 64) and the tree length (corresponding to EF x3 or x5 of previous analyses). Evolution is parametrized as slower and clustered. Each point represents the average of 150 independent simulations. Error bars show the standard error of the mean.

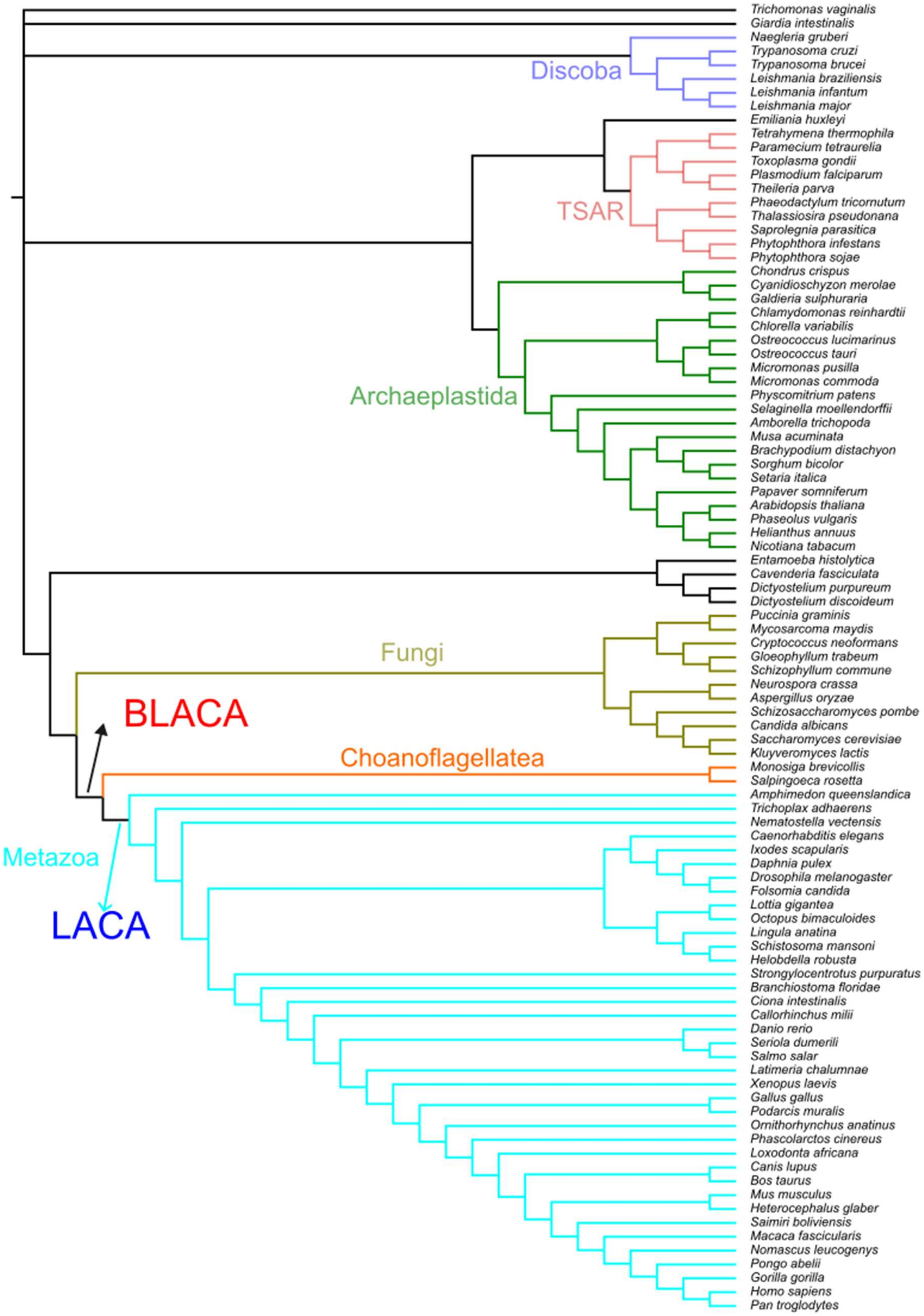


**Supplementary Materials, Figure 18: Phylogenetic tree of the 95 extant species used in our study.**
